# Mechanical Unloading Partially Restores Myocardial Signaling in Pediatric Dilated Cardiomyopathy

**DOI:** 10.64898/2026.12.21.775623

**Authors:** Valerii Iaprintsev, Marcos Sande-Melon, Antonia T.L. Zech, Hannah A. Huckstep, Hayley L. Pointer, Adam T. Piers, Ingrid King, Tabitha Cree, Edward Buratto, Stephanie Perrier, Kathy Karavendzas, Robert G. Weintraub, Jacob Mathew, Christian P. Brizard, Richard J. Mills, Jodie Ingles, Igor E. Konstantinov, Sean J. Humphrey, Kevin I. Watt, David A. Elliott, Enzo R. Porrello

## Abstract

In children with end-stage dilated cardiomyopathy (DCM), ventricular assist device (VAD) support occasionally enables myocardial recovery, but relapse is common and the underlying signaling changes are poorly defined. Here we performed phosphoproteomic profiling of left ventricular myocardium from 41 children with DCM, sampled before and/or after VAD support, and 14 healthy donors, quantifying 69,927 phosphosites. Unloading shifted 82.5% of disease-associated phosphosites toward the healthy state, but only 14.1% were significantly restored, and unloaded hearts remained molecularly distinct. Kinase signaling related to fibrosis, Rho GTPase and adrenergic signaling showed the strongest recovery toward donor levels after unloading, whereas ERK/MAPK, AMPK and metabolic signaling recovered least. Simulating mechanical unloading *in vitro* in human cardiac organoids identified a load-dependent set of core regulatory kinases which recapitulated the patient tissue response *in vivo* involving suppression of BMP type I receptor signaling. Selective inhibition of the type 1 BMP receptor ALK2 increased contractile force in iPSC-derived cardiac organoids from a child with DCM harbouring a pathogenic variant in *TPM1* and isogenic control tissues. These data define recovered and persistent signaling after mechanical unloading in children and identify candidate therapeutic targets to facilitate myocardial recovery.

## Introduction

Heart failure (HF) in children has a poor prognosis and, in most cases, leads to cardiac transplantation^1^. In the pediatric population, excluding congenital heart disease, HF most commonly results from dilated cardiomyopathy (DCM), a progressive condition that may arise from pathogenic genetic variants, myocarditis, or idiopathic causes^2–4^. Regardless of etiology, DCM shares a consistent clinical phenotype characterised by ventricular dilation and systolic dysfunction^5^. In children, pharmacological treatment incorporates elements of adult guideline-directed medical therapy^6,7^. However, this approach fails to halt disease progression, and almost up to 40% of children either require transplantation or face mortality within two years of diagnosis^8,9^. Moreover, donor organ availability is severely limited for small children^10^, and transplant waiting-list mortality is high^11^, underscoring the need for novel therapeutic strategies.

An important observation from the clinical experience with ventricular assist device (VAD) support is that a subset of patients bridged to heart transplantation with a VAD undergo sufficient myocardial recovery to permit device removal without transplantation^12,13^. Reported recovery rates are around 9% and include not only patients with postcardiotomy- or myocarditis-associated HF, but also those with familial or idiopathic DCM^14^. Further, advances in clinical management strategies have improved recovery rates over time^15^. The capacity for myocardial improvement may be greater in children compared to adults, due to the higher plasticity of the immature myocardium^16^. Critically, even in patients who show sufficient recovery following VAD removal, the risk of HF relapse remains high^17^, indicating that mechanical unloading of the heart alone does not fully resolve the underlying disease state.

Our mechanistic understanding of myocardial recovery during unloading is largely derived from adult or animal studies and remains incomplete^18–23^. Proteomic and transcriptomic profiling have identified numerous adaptations in the unloaded failing heart, but changes in phosphorylation-level signaling dynamics remain far less well characterised, especially in children^24^. Phosphorylation governs all aspects of cardiomyocyte function including sarcomere assembly, calcium handling, stress responses and energy metabolism^25^. Defining the phosphoproteome of the failing pediatric heart before and after VAD support offers an opportunity not only to identify molecular drivers of DCM, but also to uncover the signalling pathways through which mechanical unloading promotes beneficial remodelling and functional recovery. Furthermore, molecular programmes that persist despite support, or are newly induced by VAD, may underlie the risk of relapse.

In this study, we report the findings of mass spectrometry (MS)-based proteomic and phosphoproteomic analysis of left ventricular (LV) myocardial tissue from 41 children with DCM at the time of VAD implantation and/or cardiac transplantation, alongside healthy donor hearts (n=14). Proteomic profiling of 55 individuals at unprecedented depth provides a large and comprehensive dataset to enable the identification of the signaling cascades perturbed in pediatric DCM and the response to VAD implantation. This dataset encompasses nearly 70,000 phosphosites, with a median of 22,618 phosphosites detected per sample **(Supplementary Figure S1, A-D)**. The aims of this study were to: (1) characterise the phosphorylation landscape of end-stage pediatric DCM and identify a conserved disease signature despite clinical heterogeneity; (2) define the magnitude, and pathway specificity, of molecular recovery induced by long-term mechanical unloading; and (3) identify phosphorylation programmes that remain persistently dysregulated or uniquely induced by the unloaded state.

## Methods

### Study Population and Ethics

The study cohort comprised 41 children with DCM who underwent VAD implantation at the Royal Children’s Hospital and subsequently reached a primary clinical endpoint of myocardial recovery, heart transplantation, or death. Myocardial tissue from 14 healthy donor hearts was included as the control group. This study was approved by The Royal Children’s Hospital Human Research Ethics Committee (HREC 38192; approved 16 March 2023). Clinical data were collected retrospectively from electronic medical records. Available donor metadata were limited to age and sex. Informed consent was obtained from all human participants, and studies were conducted in accordance with the approved protocols and guidelines from the National Health and Medical Research Council of Australia.

### Myocardial Tissue Acquisition

Myocardial tissues from children with DCM were collected from patients undergoing implantation of a VAD, or during heart transplantation for end-stage HF at the Royal Children’s Hospital. All patients undergoing these procedures between 2017 and 2023 were included. During VAD implantation (n = 28), LV tissues were collected from the ventricular core excised to create the apical opening for the VAD inflow cannula. At cardiac transplantation (n = 24), samples were obtained from myocardium adjacent to the inflow cannula orifice, avoiding the immediate cannulation site. Healthy donor myocardial samples were obtained by endomyocardial excision from the apical region of the LV (n = 14) through the mitral valve. Eleven patients contributed paired samples at both implantation and transplantation. Three samples (one transplant, one donor, one implantation) were excluded following quality control, leaving 63 samples (27 implantation, 23 transplantation, 13 donor) for analysis.

### Sample Preparation

After collection, tissues were washed immediately in cold Plasma-Lyte solution, transported on ice, and stored at −80 °C within 60 min of acquisition. Frozen tissue was pulverised under liquid nitrogen. Powdered tissue (12–87 mg wet weight) was resuspended in 180 µL of lysis buffer (4% sodium deoxycholate [SDC], 100 mM Tris-HCl, pH 8.5) and heated at 95 °C for 5 min with shaking at 1,500 rpm. It was then sonicated (30% output, 3 s on/3 s off, 15 s total) and cleared by centrifugation (14,000 × g, 15 min, room temperature). Protein concentration was determined by bicinchoninic acid (BCA) assay. Proteins were reduced and alkylated with 10 mM tris(2-carboxyethyl)phosphine (TCEP) and 40 mM 2-chloroacetamide (CAA) at 45 °C for 5 min, followed by 40 min at room temperature. To remove lipids and other interfering material, proteins were precipitated with methanol/chloroform/water and washed with methanol. They were then resolubilised in SDC buffer and precipitated again overnight with acetone and NaCl at −30 °C. Pellets were air-dried, resuspended in SDC buffer with sonication, and quantified again by BCA assay. For each sample, 150 µg of protein in 150 µL of SDC buffer was digested with Trypsin/Lys-C (1:50 enzyme:protein, 18 h, 37 °C, 1,500 rpm). Phosphopeptides were enriched using the EasyPhos protocol^26^.

The EasyPhos flow-through was kept for total proteome analysis. An aliquot containing 10 µg of peptides was diluted with water to 100 µL, mixed with an equal volume of 99% ethyl acetate/1% trifluoroacetic acid (TFA), and desalted on SDB-RPS StageTips^27^. Tips were washed with 99% isopropanol/1% TFA and then with 0.2% TFA/5% acetonitrile (ACN). Peptides were eluted with 5% ammonium hydroxide/25% ACN, dried under vacuum at 45 °C, and stored at 4 °C until analysis.

### LC-MS/MS

Peptides were resuspended in loading buffer (2% ACN, 0.3% TFA) and analysed by liquid chromatography–tandem mass spectrometry (LC-MS/MS) on in-house packed 55 cm × 75 µm i.d. columns (1.9 µm ReproSil-Pur C18 AQ, Dr. Maisch) kept at 60 °C, using a Vanquish Neo UHPLC coupled to an Orbitrap Astral mass spectrometer (Thermo Fisher Scientific, Bremen, Germany). Buffer A was 0.1% formic acid, buffer B was 80% ACN/0.1% formic acid, and the flow rate was 400 nL/min. Phosphopeptides were separated over a 30 min gradient (3–19% B over 20 min, then 19–41% B over 10 min). Proteome samples were separated over a 65 min gradient (10–35% B over 50 min, then 35–60% B over 15 min). Data were acquired by data-independent acquisition (DIA): one MS1 scan (380–980 m/z, resolution 240,000, AGC target 5 × 10⁶) followed by 300 DIA MS/MS scans across 380–980 m/z with 2 m/z isolation windows and no overlap. Fragmentation was by HCD (AGC target 5 × 10⁴, maximum injection time 3.5 ms, normalised collision energy 24% for phosphopeptides and 23% for proteome), with fragments detected in the Astral analyser.

### Data Processing

Raw data were analysed by directDIA in Spectronaut (v19.1; Biognosys) against the human UniProt database (January 2024), with default settings and precursor and protein q-value cut-offs of 0.01. For phosphoproteomics, PTM localisation was enabled (Phospho [STY]) with a localisation probability cut-off of 0.75, so that only class I sites were retained, and peptides were collapsed to phosphosites (PTM consolidation: sum). For the proteome, cross-run normalisation was disabled. Downstream processing was performed in R (v4.4.2). For phosphosites, intensities below 3 were set to missing as indistinguishable from background noise, and data were log2-transformed and median-centred. For proteins, contaminants, decoys and proteins quantified in fewer than 75% off samples in each condition were removed, and intensities were log2-transformed and median-centred.

### Human cardiac organoids

Cardiac organoids were generated in the Heart-Dyno platform as previously described^28^. Mechanical unloading experiments used the non-diseased human induced pluripotent stem cell (hiPSC) line PB010.5^29^. After functional consistency screening, organoids were unloaded by detaching them from one of the two elastic poles, which relieves passive tension. They were then maintained for 1 h or 24 h alongside attached controls and collected (n = 3 pooled replicates per group). Samples were lysed in 50 µL SDC buffer, heated, sonicated and cleared as described for tissue. Then 50 µg of protein per sample in 135 µL SDC buffer was reduced and alkylated (10 mM TCEP, 40 mM CAA, 45 °C, 5 min) without precipitation, digested with Trypsin/Lys-C (1:50, 18 h, 37 °C), and enriched for phosphopeptides by EasyPhos. LC-MS/MS acquisition and phosphosite processing were as described for tissue, except that data were searched in Spectronaut v19.3 against the human UniProt database (March 2025). Total proteome was not acquired for organoids, so phosphosite intensities were not normalised to protein abundance.

BMP type I receptor inhibition experiments used a patient-derived hiPSC line carrying a heterozygous TPM1 variant (NM_001018005.2:c.475G>A, p.Asp159Asn; rs397516373), classified as likely pathogenic for DCM (ClinVar RCV000036335), together with its isogenic gene-corrected control. To unload the organoids, after functional consistency screening, they were detached from one of the two elastic poles, which relieves passive tension. They were then maintained for 1 h or 24 h alongside attached controls, collected (n = 3 pooled replicates per group), and processed for phosphoproteomics as described for myocardial tissue. *TPM1* c.475G>A organoids were treated with 2.5 µM K02288, ML347, LDN-212854 or LDN-214117 for 24 h and 48 h, each compared with a matched vehicle control (DMSO). Force and contractile kinetics were measured from pole deflection using Tempo.ai, developed by Dynomics Inc as previously described^30^. Each inhibitor-treated group was compared with its matched vehicle (DMSO) control by two-tailed Mann–Whitney test, with n denoting individual organoids. Significance was set at p < 0.05.

### Bioinformatics and Statistics

For differential phosphorylation analysis, phosphosite entries where multiple phosphosites were found on the same peptide holding the exact same quantitative values were concatenated. Repeating the analysis without concatenation gave identical log₂ fold changes and retained 96.5–98.5% of significant phosphosites across comparisons. All phosphosites were then normalized to total proteome abundances and filtered, for each comparison, to retain sites quantified in ≥75% of samples in both groups. Differential abundance analysis was then performed using the limma package^31^, fitting a linear model with condition, age and sex as covariates (∼0 + condition + age + sex), with phosphosites considered differentially regulated at Benjamini–Hochberg adjusted p < 0.05 and |log₂ fold change| > 0.5. To assess sex effects, the variance attributable to sex was estimated with variancePartition, and limma results were compared with and without the sex covariate **(Supplementary Figure S2, A-C)**. Kinase activity inference was performed using the Fisher enrichment analysis module of The Kinase Library^32^ and outlined as follows: differentially regulated phosphosites (|log₂ fold change| > 1) were submitted to the serine/threonine kinome analysis, which assigns each phosphosite its top-ranked predicted upstream kinases and tests enrichment of each kinase among upregulated and downregulated sites by Fisher’s exact test against the background of all quantified sites. A kinase rank threshold of 15 was applied, and default parameters were used otherwise. Kinases were considered significantly regulated at FDR < 0.05. Over-representation analysis was carried out with Enrichr^33^. Recovery scores (RS) were computed for the 979 phosphosites comprising the “disease signature”, defined as sites significantly regulated between the Healthy and Before unloading groups. For each site, group-level median log₂ intensities were computed, and a recovery score defined as RS = 1 − |After unloading − Healthy| / |Before unloading − Healthy|. RS = 1 indicates complete normalisation to the healthy median and RS ≤ 0 indicates that the phosphosite was no closer to the healthy median after unloading. Each phosphosite was then assigned to one of the following four classes. Sites that ended no closer to the healthy median than they began were classified as negative (RS ≤ 0). Sites that moved toward the healthy median without reaching it were classified as minimal recovery (0 < RS < 0.25) or partial recovery (RS ≥ 0.25). Sites that moved past the healthy median, ending on the opposite side, were classified as overshoot. Distance analyses were derived from principal component analysis. Protein–protein interaction networks were constructed with STRING and visualised in Cytoscape using Omics Visualizer. All other analyses were performed in R, and plots were generated using ggplot2. Total proteome data were filtered and analysed with limma as above, omitting the concatenation and total-proteome normalisation steps, and using the same significance thresholds.

Associations with clinical severity were assessed in disease samples only (28 before unloading, 22 after unloading), using normalized log₂ intensities against log-transformed B-type natriuretic peptide and body surface area-adjusted left ventricular end-diastolic diameter. Because patients were sampled at two timepoints, significance was determined by linear regression of phosphosite intensity on the clinical variable with timepoint as a covariate, with Benjamini–Hochberg adjustment applied across all 11,221 tested phosphosites. Spearman rank correlation coefficients were computed separately and used as effect size estimates. Sites were considered correlated at FDR < 0.05 and |ρ| > 0.5.

### Data and Code Availability

The proteomics and phosphoproteomics data generated in this study have been deposited to the ProteomeXchange Consortium via the PRIDE partner repository under accession numbers **PXD087265** (myocardial tissue dataset) and **PXD088258** (cardiac organoid dataset). The datasets are currently held private and will be made available upon publication.

## Results

### Clinical Characteristics of Patient Cohorts

The experimental workflow is depicted in **Figure 1A**. The study cohort comprised 41 children with DCM, together with 14 healthy donors. Sex distribution and age did not differ between disease groups (**Figure 1B, C).** Sex explained a negligible proportion of phosphosite variance (median 0.0%), and including it as a covariate left fold changes unchanged (r = 0.999) and retained 91–95% of differentially phosphorylated sites **(Supplementary Figure S2, A-C)**. Forty patients required VAD support as a bridge to transplantation, and one patient received transplantation as an initial surgery. Brain natriuretic peptide (BNP) levels at time of VAD implantation and cardiac transplantation were reduced following mechanical unloading (**Figure 1D**, median 2433.5 [IQR 975.5–3715.8] ng/L at VAD vs. 159.0 [IQR 74.0–532.0] ng/L at transplantation; Table 3). Similarly, left ventricular end diastolic diameter (LVEDd) was significantly reduced after mechanical unloading (mean 5.01 cm [SD ±1.37] vs. 4.41 cm [SD ±1.19], p < 0.0001; **Figure 1E**, complete echocardiographic data provided in Table 3). As formal weaning trials with decreases in device speed were not performed in this cohort, echocardiographic parameters were recorded under full support. A representative example of LVEDd measurement is shown in **Figure 1F**. At the time of analysis, all patients had reached a primary endpoint: transplantation (n = 32, 78%), recovery with device removal (n = 4, 10%), or death (n = 5, 12%). Detailed patient characteristics are in **Tables 1**–**4**.

**Figure 1.**
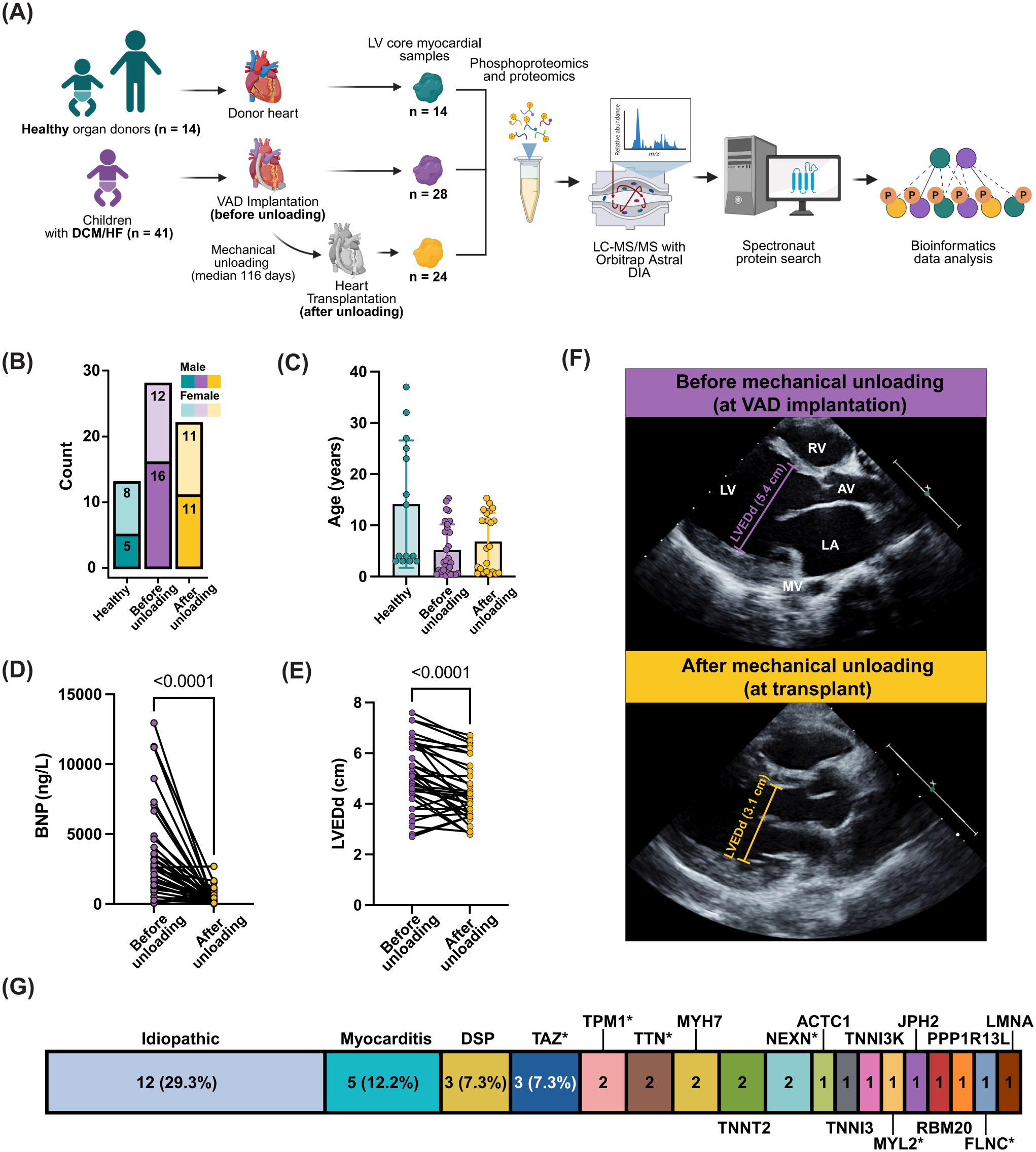
(A) Flow-chart depicting the experimental workflow, including patient enrolment, myocardial tissue collection at three stages (Healthy, n=14; Before unloading, n=28; After unloading, n=24), sample processing by LC-MS/MS with Orbitrap Astral DIA, and downstream bioinformatic analyses. (B) Stacked bar plot of sex distribution across the three groups. (C) Bar plot of age distribution across the three groups (dots represent individuals). (D–E) Paired line plots showing individual-level changes in BNP (ng/L) and LVEDd (cm) before and after mechanical unloading; statistical significance assessed by paired t-test. (F) A patient’s representative paired long-axis echocardiographic images at VAD implantation and heart transplantation stages, illustrating LVEDd reduction following mechanical unloading. (G) Tile plot showing aetiological heterogeneity of the DCM cohort, including idiopathic, myocarditis-associated, and genetically confirmed causes (n = number of cases in the cohort).

**Table 1.** Basic patient characteristics of the study cohort.

| **Characteristic** | **Study cohort, n = 41** |
|---|---|
| Age, years, median (IQR) | 2.7 (0.6–9.8) |
| Weight, kg, median (IQR) | 11.8 (7.8–35.9) |
| Height, cm, median (IQR) | 84 (65–143) |
| Male, n (%) | 23 (56.1) |
| Weight group: <5 kg | 6 (14.6) |
| Weight group: 5–10 kg | 12 (29.3) |
| Weight group: >10 kg | 23 (56.1) |
| BSA, m<sup>2</sup>, median (IQR) | 0.5 (0.4–1.2) |
| Dilated cardiomyopathy, n (%) | 35 (85.4) |
| Myocarditis, n (%) | 6 (14.6) |
| INTERMACS profile 1, n (%) | 15 (36.6) |
| INTERMACS profile 2, n (%) | 15 (36.6) |
| INTERMACS profile 3, n (%) | 10 (24.4) |
| INTERMACS profile 4, n (%) | 1 (2.4) |
| Bridge to transplantation, n (%) | 35 (85.4) |
| **Outcome, n (%)** |  |
| Heart transplantation | 32 (78.0) |
| Device removal due to recovery | 4 (9.8) |
| Death | 5 (12.2) |
| Composite successful outcome | 36 (87.8) |
| **Cause of death, n (%)** |  |
| Multiple organ failure | 1 (20.0) |
| Fatal neurological event | 3 (60.0) |
| Device/cannula complication | 1 (20.0) |

BSA: body surface area; INTERMACS: Interagency Registry for Mechanically Assisted Circulatory Support; IQR: interquartile range

**Table 2.** Devices used for mechanical circulatory support.

| **Device type, n (%)** | **Study cohort, n = 41** |
|---|---|
| LVAD | 35 (87.5) |
| BiVAD | 5 (12.5) |
| Berlin Heart EXCOR | 25 (62.5) |
| HeartMate 3 | 5 (12.5) |
| HeartWare | 10 (25.0) |
| Pulsatile device | 25 (62.5) |
| Continuous-flow device | 15 (37.5) |
| Previous ECMO | 15 (36.6) |
| ECMO support time, days, median (IQR) | 5 (3–7) |
| Ventilatory support | 30 (73.2) |
| **Duration of support, n (%)** |  |
| <20 days | 4 (9.8) |
| 100–150 days | 5 (12.2) |
| 150–200 days | 3 (7.3) |
| >200 days | 14 (34.1) |
| >300 days | 5 (12.2) |
| Overall support time, median (IQR), days | 116 (78.3–222.8) |

BiVAD: biventricular assist device; ECMO: extracorporeal membrane oxygenation; IQR: interquartile range; LVAD: left ventricular assist device

**Table 3.** Echocardiographic and brain natriuretic peptide measurements at VAD implantation and cardiac transplantation.

| **Measurement, median (IQR)** | **Before unloading** | **After unloading** |
|---|---|---|
| Fractional shortening, % | 10 (5.8–13.7) | 10.9 (2.4–18.4) |
| Ejection fraction, % | 19.5 (13.0–26.1) | 24.2 (5.5–38.8) |
| LV end-diastolic diameter, z-score | 6.7 (3.7–8.3) | 5.1 (2.4–6.6) |
| LV end-systolic diameter, z-score | 11.1 (8.5–13.1) | 8.7 (5.7–11.2) |
| Brain natriuretic peptide, ng/L | 2433.5 (975.5–3715.8) | 159.0 (74.0–532.0) |
| BNP >7000 ng/L, n (%) | 6 (14.6) | — |

BNP: brain natriuretic peptide; LV: left ventricle

**Table 4.**
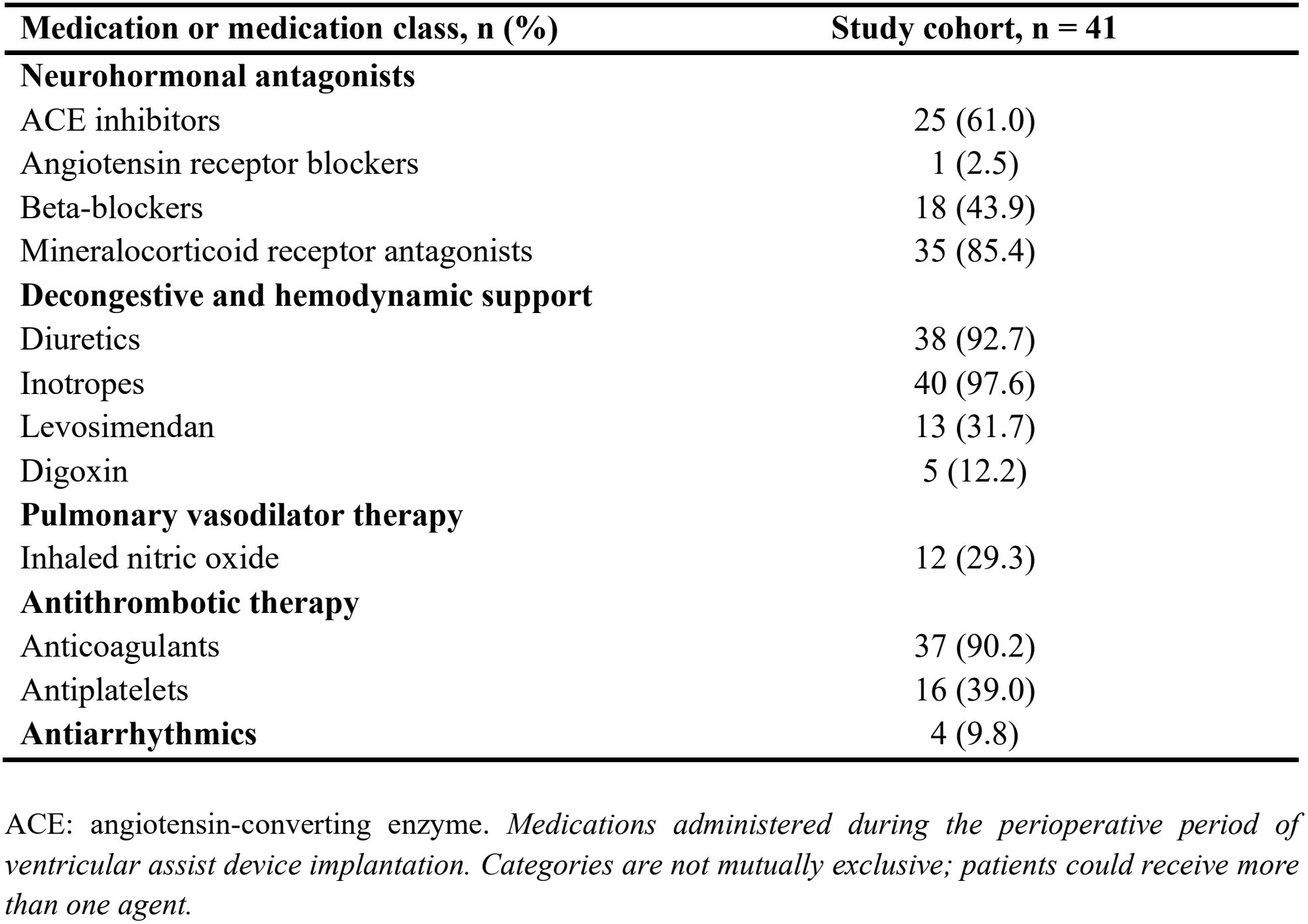
Perioperative medications.

Five patients required long-term biventricular support (BiVAD), indicating more severe or generalised disease (**Table 2**). A further 15 patients required ECMO before transition to long-term VAD support, which also identifies a subgroup with a more severe clinical presentation.

Four patients were successfully weaned from support: two with idiopathic DCM and two with parvovirus-positive myocarditis. Both patients with idiopathic DCM relapsed into heart failure and died 45 and 151 days after device explantation, although both had complicated clinical courses. The first was weaned after only 14 days of support, following chylothorax requiring thoracic duct ligation, pneumonia, and subdural haemorrhage with severe neurological sequelae, after which the family chose not to pursue bridge-to-transplant support. The second was weaned after 559 days of support and, because of short bowel syndrome secondary to necrotising enterocolitis, was ineligible for transplantation or repeat VAD support. Both patients with myocarditis (supported for 221 and 229 days) remain well at 5-year follow-up.

### Heterogeneity of dilated cardiomyopathy etiology in children

All cardiomyopathy samples were included in the primary analysis irrespective of underlying etiology (**Figure 1G**). Of the 41 patients, 24 (58.5%) had a confirmed or likely pathogenic genetic variant identified, 12 (29.3%) remained idiopathic, and 5 (12.2%) had prior myocarditis. Myocarditis-associated samples were retained since these patients had no active inflammation at tissue collection, and their clinical course, including prolonged VAD support and listing for transplantation, was consistent with end-stage DCM, emphasising that disease progression may persist during VAD support regardless of the initial trigger. A sensitivity analysis excluding these patients showed strong concordance with the primary results **(Supplementary Figure S3, A–E)**.

### Mechanical Unloading Partially Restores a Healthy Phosphorylation Signature

#### Directional recovery of disease-associated phosphosites with persistent global remodelling

Mass spectrometry analysis generated a phosphoproteomic dataset of 69,927 phosphorylation sites identified across 6,560 proteins. Differential phosphorylation analysis was performed across three groups: Healthy (n = 13), Before unloading (n = 28), and After unloading (n = 22; **Figure 2A**). After prefiltering for phosphosites present in at least 75% of samples in both groups of a comparison, ∼11,000 phosphosites were included for downstream processing. Principal component analysis (PCA) did not demonstrate consistent group separation along PC1 (9.8%) and PC2 (7.3%; **Figure 2B**). A modest shift in the After unloading group in the direction of the Healthy group was observed supporting a partial molecular restoration after mechanical unloading (**Figure 2B**).

**Figure 2.**
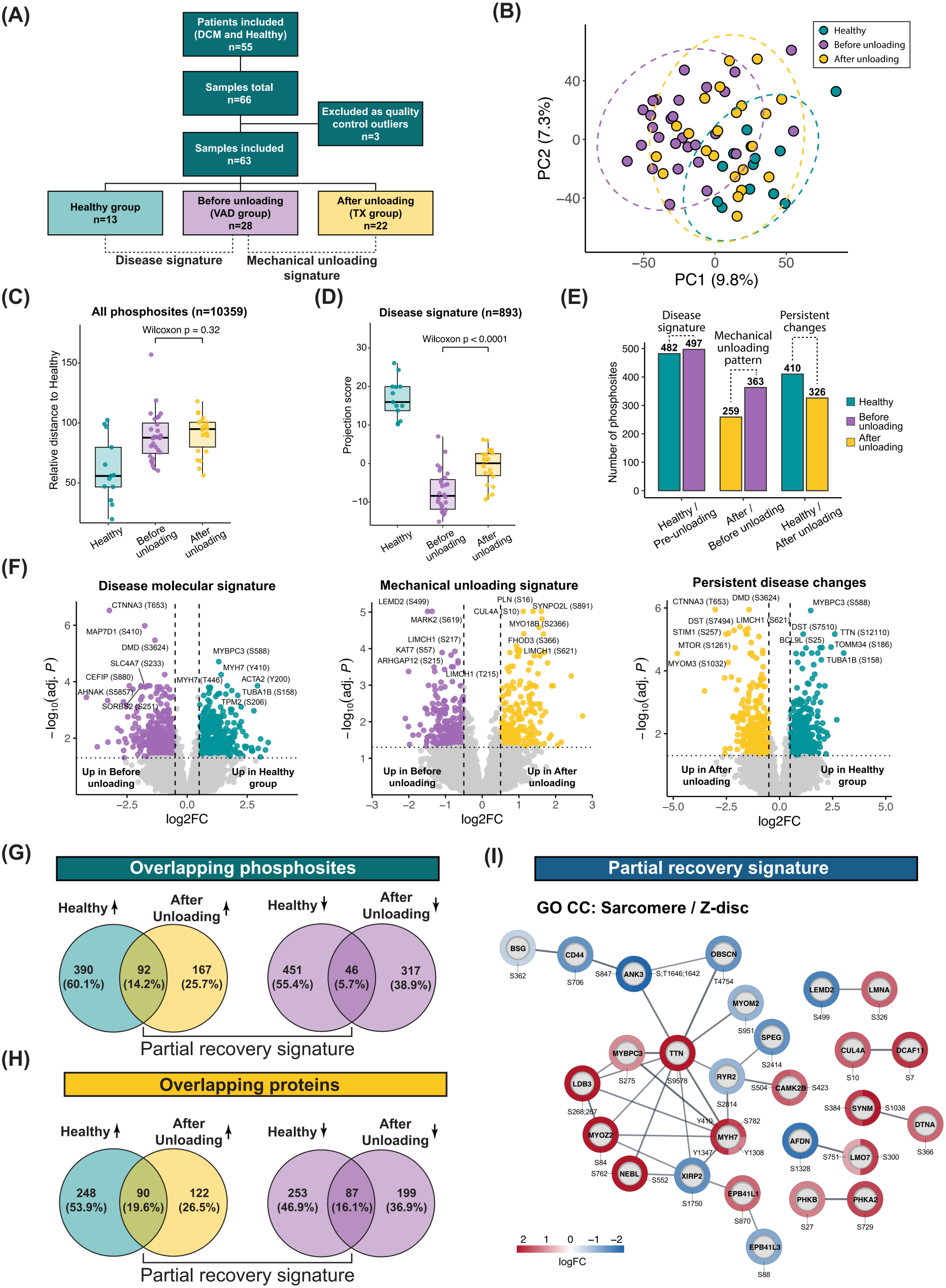
(A) Flow diagram showing sample allocation across the three groups and excluded samples. (B) Principal component analysis of all included samples, demonstrating intermediate positioning of the After unloading group between Healthy and Before unloading along PC1 (9.8%) and PC2 (7.3%). (C, D) Box plots showing Euclidean distance to the healthy centroid (A; all phosphosites, Wilcoxon p=0.32) and projection score onto the disease signature axis (D; disease signature sites, Wilcoxon p<0.0001) for all three groups. (E) Bar plot showing the number of significantly differentially phosphorylated sites per pairwise comparison (p adj < 0.05, |log2FC| > 0.5). (F) Volcano plots for each of the three pairwise comparisons (Healthy / Before unloading, After / Before unloading, Healthy / After unloading) with most dysregulated phosphosites labelled. (G, H) Venn diagrams showing overlap of significantly dysregulated phosphosites (G) and corresponding proteins (H) between Healthy / Before unloading and After / Before unloading comparisons, for upregulated and downregulated sets separately. (I) Protein-protein interaction network of phosphosites shared between Healthy / Before unloading and After / Before unloading, representing the partial recovery signature; node colour reflects log2FC direction and magnitude; network is enriched for GO CC: Sarcomere/Z-disc with STRINGdb.

Global phosphoproteomic divergence from healthy myocardium, measured as Euclidean distance to the healthy centroid in PCA space, did not differ significantly between Before and After unloading groups (Wilcoxon p = 0.32; **Figure 2C**). However, when this analysis was restricted to the disease-associated phosphosites (n = 893), per-sample projection scores showed a significant After unloading shift toward the healthy centroid (Wilcoxon p < 0.0001; **Figure 2D**). These results indicate i) directional normalization of disease-associated phosphorylation patterns after VAD support; and ii) broader phosphoproteomic remodelling, encompassing phosphosites not specifically tied to the DCM signature, which maintain overall separation from healthy myocardium. This may reflect a combination of unloading-specific molecular adaptation and ongoing disease-related remodelling.

#### Mechanical unloading leads to incomplete recovery in the pathogenic phosphoproteome

Differential phosphorylation analysis identified 979 dysregulated phosphosites between Healthy and Before unloading groups (497 increased and 482 decreased in Before unloading; defining the “*disease molecular signature”)*. When comparing Before unloading and After unloading groups, 622 sites were identified (363 increased and 259 decreased in After unloading; the “*mechanical unloading signature”)*. The third comparison across Healthy and After unloading groups showed 736 differentially phosphorylated sites (326 increased and 410 decreased in After unloading; defined as “*persistent dysregulation”*; **Figure 2E**). Volcano plots showing the results from Healthy vs Before unloading and Healthy vs After unloading clearly demonstrate the persistence of most disease-dysregulated phosphorylation sites even after unloading (**Figure 2F**).

To quantify the magnitude of recovery in the phosphoproteome following mechanical unloading, we assessed overlap between disease and unloading-associated changes at the phosphosite and protein levels. Overall, 138 of 979 disease-associated phosphosites (14.1%) recovered after unloading, including 92 of 482 upregulated and 46 of 497 downregulated sites (**Figure 2G**), defining a partial recovery phosphorylation signature enriched for sarcomeric and Z-disc proteins (**Figure 2I**). Recovery was greater, but still limited, at the protein level, with 177 of 678 proteins (26.1%) showing overlap (**Figure 2H**). Conversely, 841 of 979 phosphosites (85.9%) were unaffected constituting a sustained disease signature. STRING-based protein–protein interaction analysis identified three major clusters associated with contractile fibre/sarcomere, mRNA splicing, and carbon metabolism (**Supplementary Figure S4**), suggesting persistent disease-related dysfunction independent of load. Nevertheless, the restoration of Z-disc-associated phosphoproteome is particularly notable given the central role of the Z-disc in sarcomere organisation, force transmission, and mechanosensing, and consistent with Z-disc disruption being a hallmark of DCM progression^34,35^. These changes may therefore be particularly relevant to the heart’s structural recovery during unloading.

Correlation analysis confirmed that the After unloading phosphoproteome retains strong similarity to the Before unloading disease state: Spearman ρ increased from 0.36 across all phosphosites to 0.714 when restricted to disease-associated sites (**Figure 3A, B**). Rank-rank hypergeometric overlap of phosphosites ranked by change versus donor confirmed this. Sites deregulated at implantation were largely still deregulated in the same direction at transplant (**Figure 3C**). Given the directional similarity between the Before and After unloading signatures, we next assessed how many disease-associated phosphosites shifted toward the healthy state. Of the 856 phosphosites defining the disease signature (adjusted *p* < 0.05, |logFC| > 0.5), 706 (82.5%) showed a concordant shift toward healthy levels (**Figure 3D**). To quantify the extent of recovery, we calculated phosphosite recovery scores. Based on this metric, 150 phosphosites showed no recovery (RS < 0), 225 minimal recovery (0-0.25), 279 moderate recovery (0.25-0.5), 124 substantial recovery (0.5-0.75), and 78 near-complete recovery (>0.75; **Figure 3E**). Sites with no or minimal recovery were classified as a persistent dysregulation signature and were enriched for muscle contraction and mRNA splicing pathways (**Figure 3F**), whereas sites with moderate to near-complete recovery formed a normalization signature enriched for apoptosis-related pathways (**Figure 3G**). Together, these data show that mechanical unloading affects most disease-associated phosphorylation changes but fails to revert the phosphoproteome to that observed in healthy hearts.

**Figure 3.**
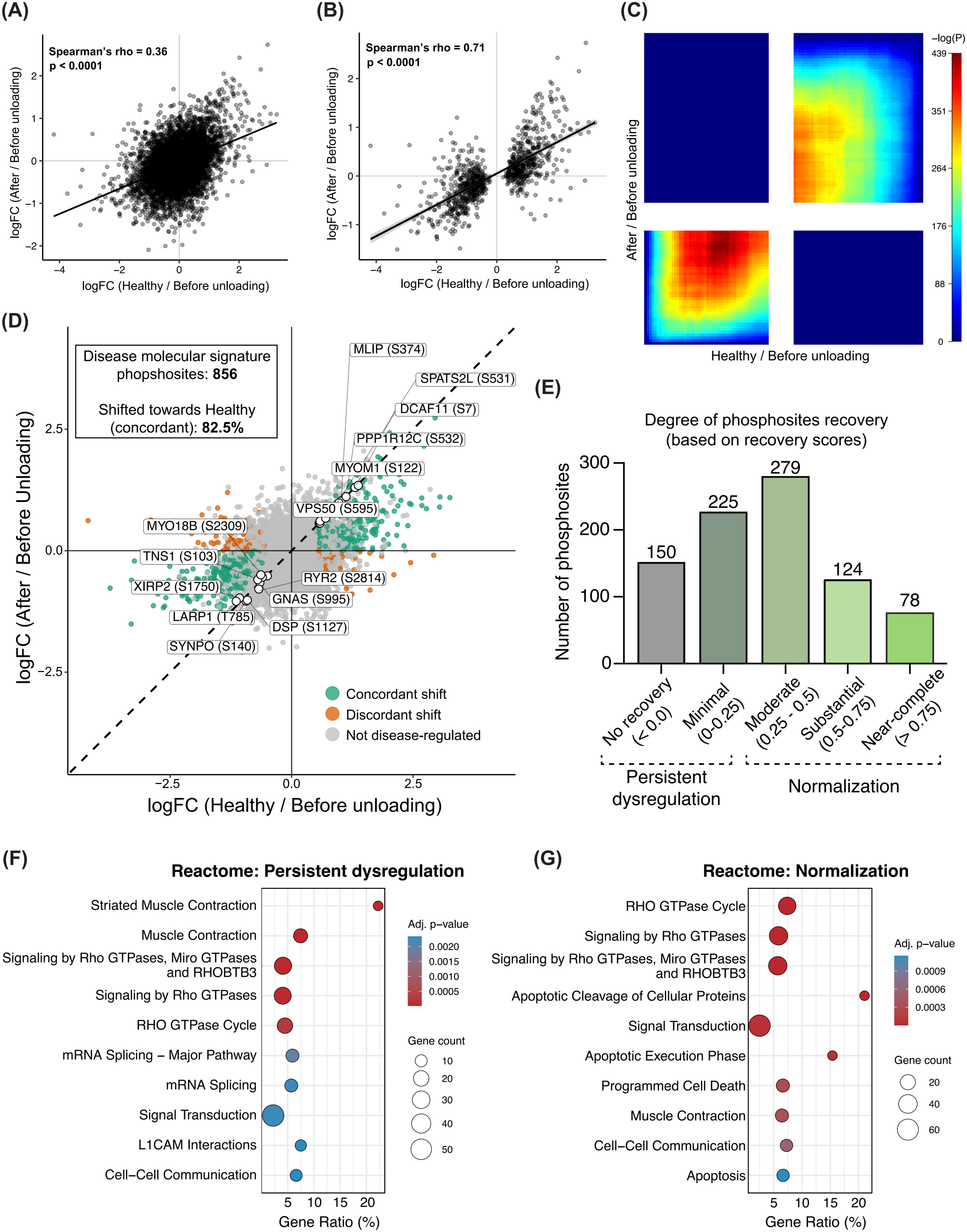
(A–B) Correlation of log2FC values between Healthy / Before unloading (x-axis) and After / Before unloading (y-axis) comparisons for all quantified phosphosites (A; n=11221; Spearman ρ=0.360) and disease-affected sites only (B; n=856; Spearman ρ=0.714). (C) Rank-rank hypergeometric overlap heatmap showing directional concordance of phosphoproteomic changes between Healthy / Before unloading and After / Before unloading comparisons. (D) Scatter plot of log2FC values in Healthy / Before Unloading (x-axis) and Healthy / After Unloading (y-axis) for disease-shifted phosphosites (n=856), coloured by concordance status; 82.5% of sites show concordant directional shift toward healthy after mechanical unloading. (E) Bar plot showing the distribution of disease-affected phosphosites across normalisation categories. (F, G) Reactome enrichment dot plots for the persistent dysregulation (no recovery and minimal categories, F) and normalization (partial + substantial + near-complete, G) phosphorylation recovery groups.

#### Defining the functional roles of recovered and non-recovered pathways due to mechanical unloading in pediatric DCM

Over-representation analysis (ORA) at the protein level using the Gene Ontology (GO) Cellular Component library identified Cytoskeleton, Intercalated Disc, and Focal Adhesion pathways as dominant themes in both the healthy and disease directions across all three comparisons, reflecting the central role of structural organisation in end-stage DCM pathophysiology (**Supplementary Figure S5, A, B**). Pathway overlap patterns are detailed in **Supplementary Figure S5, C-E**. The largest After unloading shifts towards the healthy state are in pathways for GO Biological Processes including Cardiac Muscle Contraction and Cardiac Conduction (**Figure 4A**); GO Cellular Component - Focal Adhesion and Cell–Cell Contact Zone (**Figure 4B**); and Reactome - Signaling by Rho GTPases, Signal Transduction, and Muscle Contraction (**Figure 4C**). In contrast, GO Biological Process terms for Actomyosin Structure Organisation, Myofibril Assembly, and Sarcomere Organisation showed a shift further away from the healthy state after unloading, consistent with ongoing dysregulation or adaptation at the level of the sarcomeric ultrastructure.

**Figure 4.**
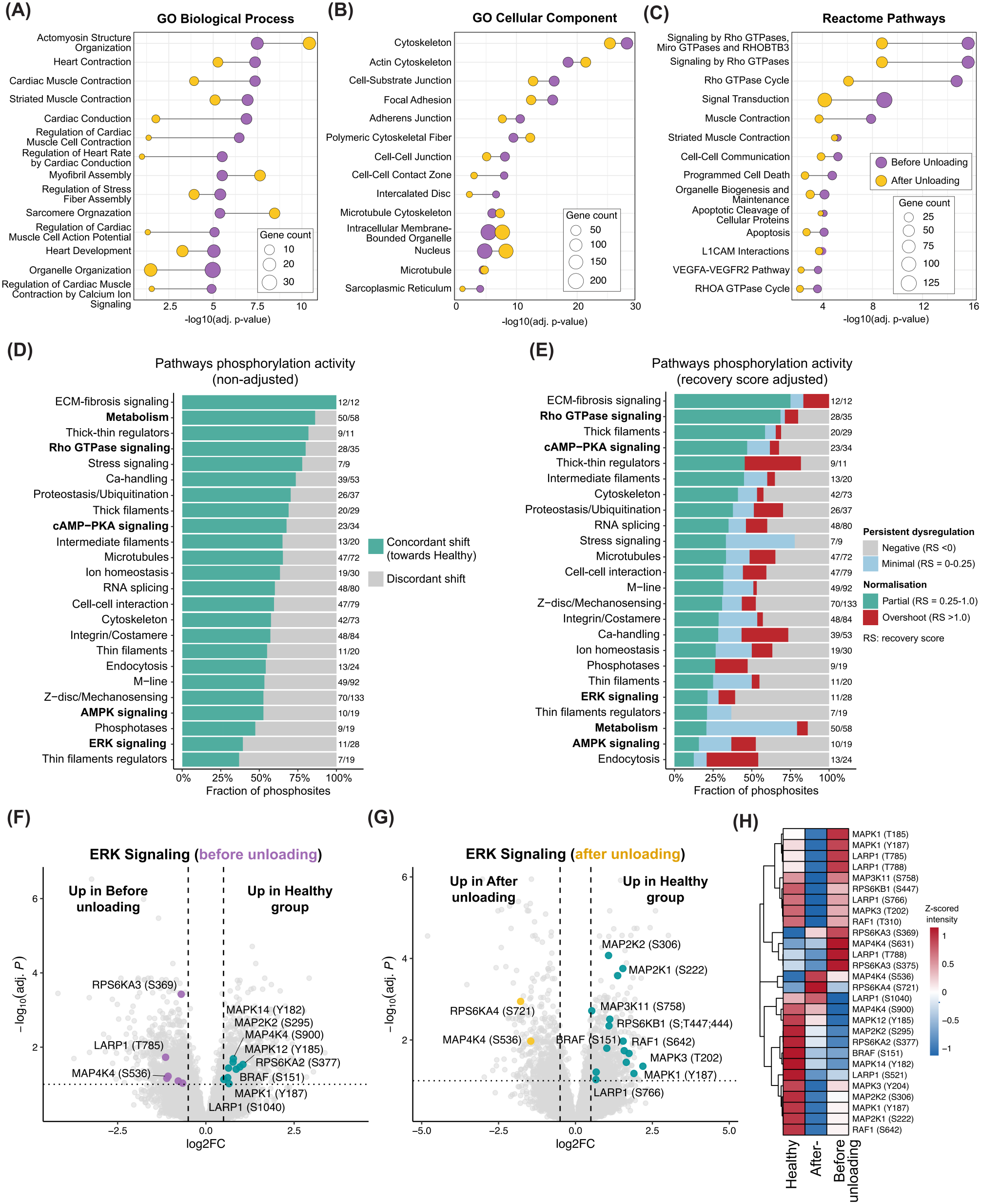
(A–C) Paired dot plots showing enrichment (−log10 adjusted p-value) of disease-dysregulated pathways before mechanical unloading (Healthy / Before unloading, purple circles) and after mechanical unloading (Healthy / After unloading, yellow circles) across GO Biological Process (A), GO Cellular Component (B), and Reactome (C) ontologies; dot size reflects gene count. (D) Stacked bar plot showing directionality of the phosphosites shift after mechanical unloading across selected pathways. Teal colour indicates shift towards Healthy intensity; grey colour indicates discordant shift; numbers indicate phosphosites with positive recovery out of total per pathway. (E) Stacked bar plot showing recovery scores per selected pathway coloured by recovery category: Minimal (0–0.25), Partial (0.25–1.0), Overshoot (>1.0), and Negative (<0). (F, G) Paired volcano plots of ERK signaling phosphosites before (F) and after (G) mechanical unloading. (H) Heatmap of z-scored intensities for ERK signaling phosphosites across all three groups.

To address overlapping gene membership in standard GO and Reactome terminology, we constructed curated protein sets with mutually exclusive pathway assignments (**Supplementary Table S1**) to further characterise unloading-related recovery and persistent dysregulation **(Supplementary Figure S6)**. Microtubules, Rho GTPase signaling, and Proteostasis/Ubiquitination pathways demonstrated recovery patterns after unloading, while M-line, Integrin/Costamere, and Cytoskeleton proteins demonstrated persistent or even worse dysregulation after unloading. Endocytosis and phosphatase activity pathways demonstrated a unique pattern indicating specific unloading-induced changes.

Additionally, by applying recovery scores (RS) to the phosphosites included in the curated pathways we assessed the degree of pathway recovery. The highest overall recovery proportions (even minimal positive RS) were observed in ECM/Fibrosis (RS = 100% of sites), Metabolism (RS = 86.2%), Thick/Thin filament regulator proteins (RS = 81.8%), and Rho GTPase signaling (RS = 80.0%). In contrast, the lowest recovery proportions were in Thin filament regulator proteins (RS = 36.8%), ERK signaling (RS = 39.3%), Phosphatase activity (RS = 47.4%), and AMPK signaling (RS = 52.6%, **Figure 4D**). However, a positive RS counts any shift toward donor levels, however small. When sites were instead grouped by how far they recovered (**Figure 4E**), many of those counted as recovering in Figure 4D had moved less than a quarter of the way back to donor levels (minimal recovery, 0 < RS < 0.25). This was particularly pronounced in the Metabolism module, where a healthy shift was observed in 86.2% (n = 50/58) of phosphosites but complete recovery in only 20.7% (n = 12/58). The strongest normalization was seen in ECM/Fibrosis signaling (RS = 75.0%), Rho GTPase signaling (RS = 68.6%), Thick filament proteins (RS = 58.6%), and cAMP–PKA–adrenergic signaling (RS = 47.1%). In contrast, AMPK (RS = 15.8%) and ERK (RS = 21.4%) signaling remained among the most consistently dysregulated pathways. Recovery scores for all phosphosites are provided in **Supplementary Table S2**. Taken together, ERK/MAPK, AMPK, and Metabolism emerge as the most consistently under-recovered pathways and are strong candidates for adjunctive therapeutic targeting.

#### Persistent dysregulation of ERK and AMPK signaling pathways after mechanical unloading in pediatric DCM

ERK/MAPK and AMPK signaling pathways are persistently dysregulated despite mechanical unloading in end-stage HF. The detailed changes in ERK signaling activity are visualised in **Figures 4F–H** with matched proteomics changes for the ERK signaling pathway shown in **Supplementary Figure S7A**. Canonical MAPK/ERK activation sites, including MAPK1^T185, Y187^, MAPK3^T202, Y204^, MAP2K1^S222^, and MAP2K2^S306^, were all reduced following VAD support (**Figure 4H**). Downstream ERK effectors also showed decreased phosphorylation, including RPS6KA3^S369, S375^ (**Figure 4H**). This pattern of progressive ERK suppression suggests that ERK hypoactivity is a feature of end-stage pediatric DCM.

In contrast to ERK, AMPK signaling was increased in Before unloading disease samples and further amplified after mechanical unloading **(Supplementary Figure S8, A-C)**. Multiple AMPK-regulated sites, including PRKAB1^S108^, RPTOR^S772^, ARMC10^S45^, ACACA^S80^, and mTOR^S1261^, showed persistent or increased phosphorylation, consistent with sustained autophagy signaling, mTORC1 suppression, mitochondrial remodelling, and reduced lipogenesis under ongoing energetic stress. Persistent AMPK activation in the After unloading myocardium may, therefore, be an adaptive response to preserve cardiomyocyte viability despite incomplete metabolic recovery. Matched proteomic changes for the AMPK pathway are shown in **Supplementary Figure S7B**. Taken together, sustained ERK hypoactivity and AMPK activation despite unloading may impair cardiomyocyte survival and myocardial function and could contribute to the limited recovery and frequent relapse observed after VAD support.

#### Kinase Activity Inference Reveals Widespread Recovery of Signaling Toward the Healthy State

Kinase activity inference provided further evidence of partial recovery of functional myocardial signaling cascades in response to mechanical unloading. We identified 69 significantly perturbed kinases in the disease molecular signature (22 upregulated in Healthy and 47 in Before unloading), 55 in the After vs Before unloading comparison (36 higher after unloading, 19 before), and 49 in the Healthy vs After unloading comparison (14 higher in Healthy, 35 in After unloading; **Figure 5A–C**). Notably, 21 of the 22 kinases suppressed in end-stage HF restored their activity (**Figure 5D**), and another 13 kinases that were pathologically activated in DCM were suppressed, after unloading (**Figure 5F**). These two groups form the kinase recovery program of VAD support and include PAK, PKA, MYLK, TGF-β and BMP receptor kinases among others, consistent with restoration of pro-survival and contractility-supporting signaling (**Figure 5E**), together with suppression of pro-fibrotic signaling (**Figure 5G**)^36–38^. Additionally, attenuation of GRK activity, whose activation status in disease is associated with chronic β-adrenergic desensitisation, suggests partial restoration of β-adrenergic receptor sensitivity, an important functional correlate of myocardial recovery^39^.

**Figure 5.**
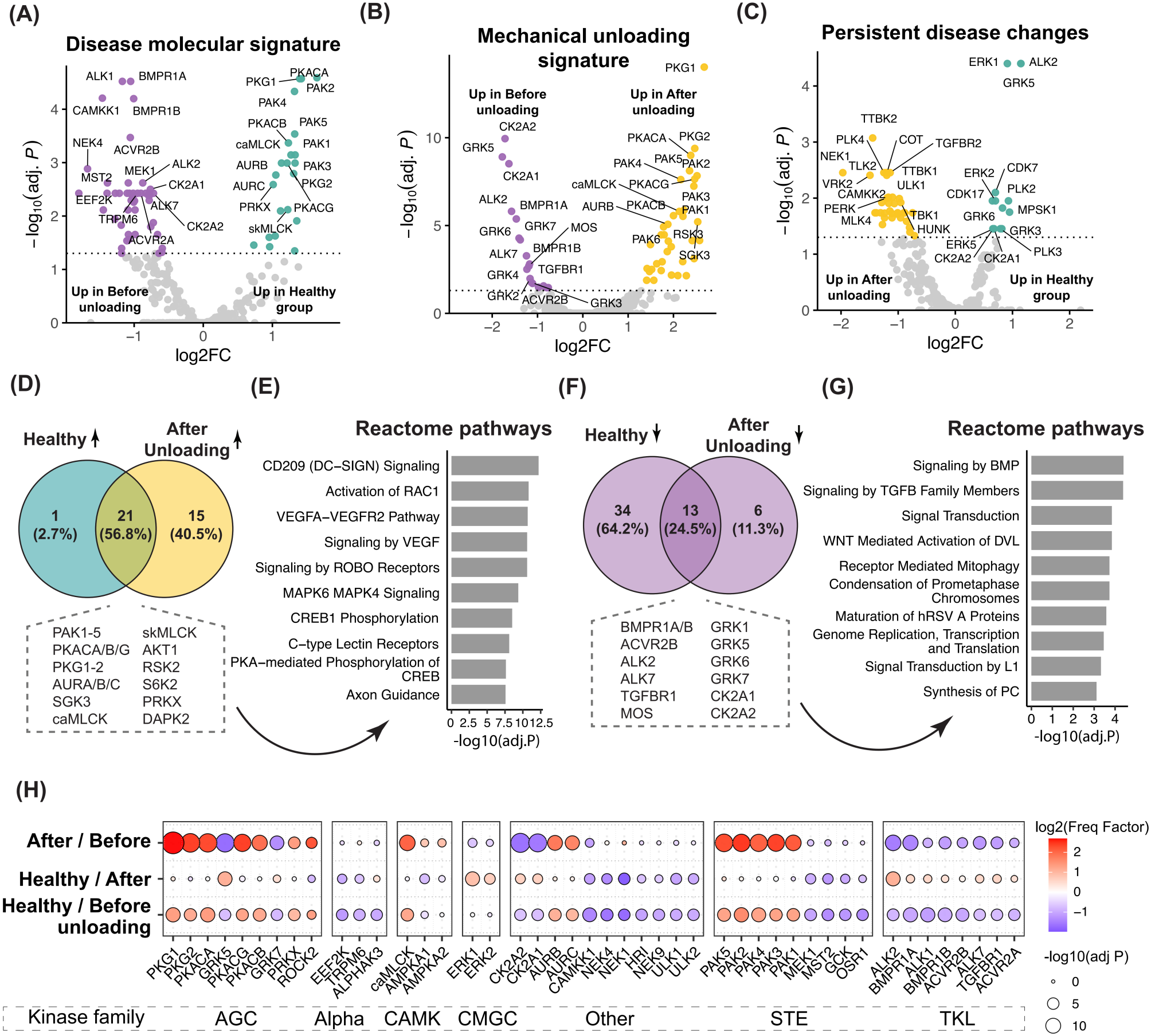
(A–C) Volcano plots depicting inferred kinase activity in Healthy / Before unloading (A), After / Before unloading (B), and Healthy / After unloading (C) comparisons, derived from Fisher’s exact test using PhosphoSitePlus kinase–substrate annotations (p adj < 0.05). (D, E) Venn diagram showing overlap of kinases with higher inferred activity in the healthy state between Healthy / Before unloading and After / Before unloading comparisons (D), with overlapping kinases listed and Reactome enrichment (E) shown to the right. (F, G) Venn diagram showing overlap of kinases with downregulated inferred activity in the Healthy / Before unloading and After / Before unloading comparisons (F), with overlapping kinases listed and Reactome enrichment (G) shown to the right. (H) Dot plot summarising inferred activity of the top 40 dysregulated kinases across all three comparisons, grouped by kinase family; dot colour reflects log2 frequency factor, dot size reflects −log10 adjusted p-value.

Additionally, 15 kinases were uniquely activated and 6 uniquely suppressed after unloading, suggesting unloading-specific or disease-progression associated effects. Moreover, VAD support failed to normalize 34 persistently activated and 1 suppressed kinase (**Figure 5H**). Taken together, this kinase inference analysis demonstrates a feature of the response to VAD-mediated unloading is the reactivation of kinase signaling required for normal heart function, including reversion of fibrosis signaling networks.

### Identification of unloading-responsive phosphosites correlated with BNP and LV remodelling

To identify phosphosites tracking disease severity, we correlated phosphorylation intensities with log10-transformed BNP (neurohormonal stress) and body surface area (BSA)-adjusted LVEDd (structural remodelling). LVEDd/BSA analysis identified 360 correlated phosphosites (FDR < 0.05, |Spearman ρ| > 0.5), with 106 positive and 254 negative correlates (**Figure 6A**). Similar analysis with BNP identified 148 correlated phosphosites, from which 135 were positively correlated and 13 negatively correlated (**Figure 6B**).

**Figure 6.**
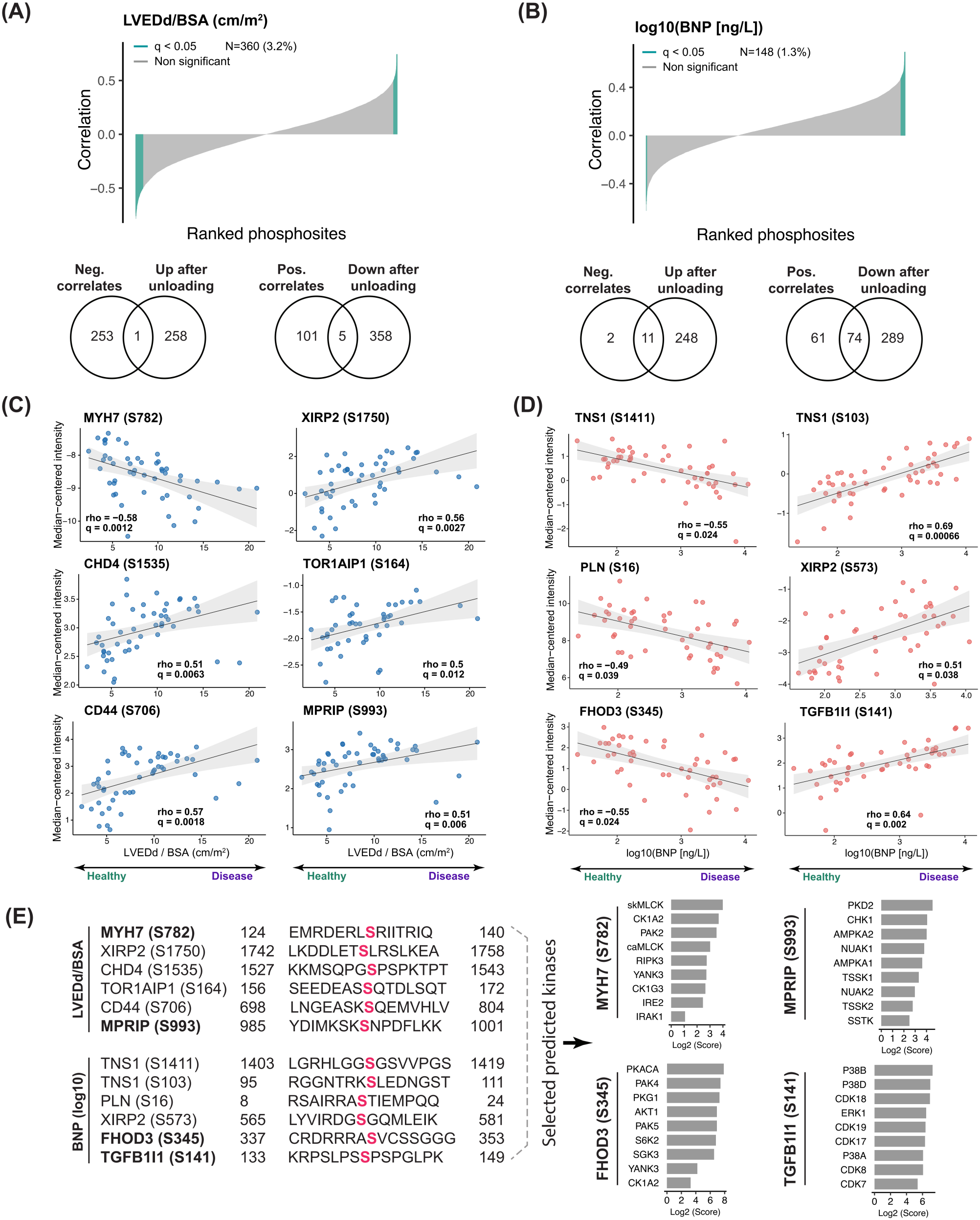
(A) Correlation rank plot of all phosphosites against LVEDd/BSA, with significantly correlated sites highlighted (q < 0.05; n=360, 3.2%); Venn diagrams below show the overlap between negatively and positively LVEDd-correlated sites and phosphosites discordantly downregulated and upregulated by mechanical unloading (After / Before unloading), demonstrating phosphosites favourably affecting disease phenotypical changes. (B) Correlation rank plot of all phosphosites against log10(BNP), with significantly correlated sites highlighted (q < 0.05; n=148, 1.3%); Venn diagrams show overlap between BNP-correlated and MCS-discordantly changed sites. (C–D) Scatter plots of median-centred phosphosite intensity against LVEDd/BSA (C) and log10(BNP) (D) for six selected correlated phosphosites each. (E) Sequence motifs and top predicted upstream kinases (log2 score) for phosphosites highlighted in panels C and D.

Overlapping these results with the mechanical unloading signature identified phosphosites favourably shifted by unloading: 6/360 for LVEDd and 85/148 for BNP (**Figure 6A, B**). Phosphosites correlating with reduced LVEDd/BSA included: MYH7^S782^, XIRP2^S1750^, CHD4^S1535^, TOR1AIP1^S164^, CD44^S706^, and MPRIP^S993^ (**Figure 6C**). The strongest associations with BNP were detected for phosphosites in TNS1^S103, S1411^, PLN^S16^, XIRP2^S573^, FHOD3^S345^, and TGFB1I1^S141^ (**Figure 6D**). These phosphosites displayed changes in intensity independent of protein abundance, consistent with a robust phosphorylation-specific signal (**Supplementary Figure S9, A, B**).

Kinases predicted to regulate phosphosites significantly associated with LVEDd/BSA or BNP (FDR < 0.05, |Spearman ρ| > 0.5) include MYLK2/3, CK1A2, PAK family kinases, AMPK, and ERK among others (**Figure 6E**). Together with the broader kinase inference analysis, these findings identify severity-associated phosphosites and upstream regulatory pathways that may guide future adjunctive strategies to improve the frequency, depth, and durability of myocardial recovery after mechanical unloading.

### Mechanical unloading in human iPSC-derived cardiac organoids identifies ALK2 as load-induced molecular target mediating cardiac functional recovery

To identify acute signaling responses to mechanical unloading, we established an *in vitro* model of mechanical unloading in iPSC-derived human cardiac organoids^28^. In this model, multicellular cardiac organoids contract against two elastic poles under mechanical load^40^. To unload the organoids, tissues were detached from one of the two elastic poles, which relieves passive tension (**Figure 7A**). Tissues were collected at 1 h or 24 h following unloading, alongside attached controls (n = 3 per group), and processed for phosphoproteomics.

**Figure 7.**
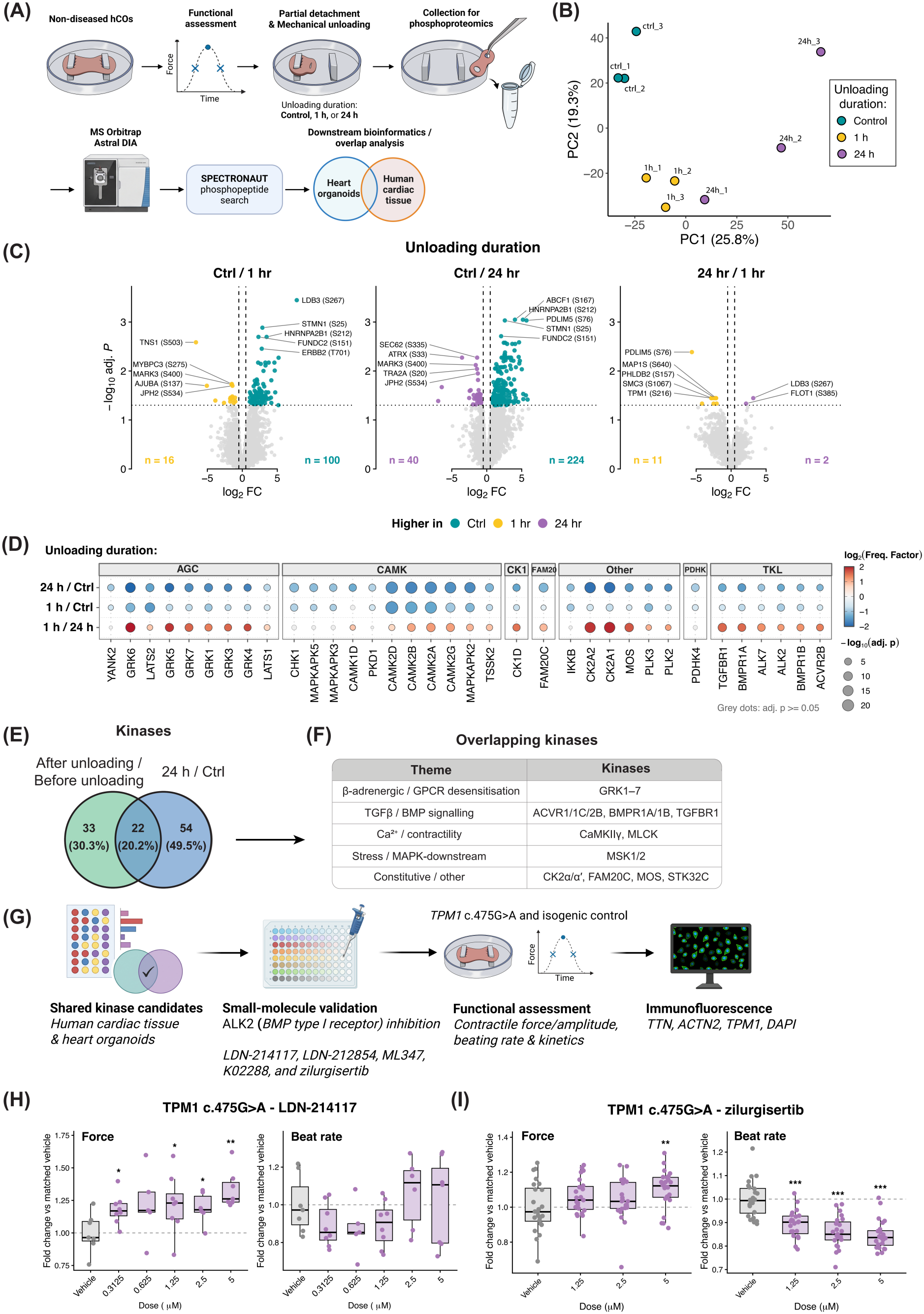
(A) Workflow of the cardiac organoid unloading experiment, phosphoproteomic analysis, and comparison with pediatric DCM myocardium. (B) Principal component analysis of control, 1-h and 24-h unloading conditions. (C) Volcano plots showing differentially phosphorylated sites between unloading conditions. (D) Kinase activity inference across unloading conditions. (E) Overlap between inferred kinase changes in organoids and pediatric DCM myocardium. (F) Major biological themes represented by overlapping kinases. (G) Workflow for functional validation of shared kinase candidates using BMP type I receptor inhibition. (H, I) Changes in contractile force and beat rate in TPM1 c.475G>A cardiac organoids following ALK2 (BMP type I receptor) inhibition with (H) LDN-214117 and (I) zilurgisertib (Welch t-test vs matched vehicle: * p<0.05).

Controls separated from both unloaded groups by PCA, with PC2 (19.3%) resolving control from 1 h and PC1 (25.8%) separating 24 h (**Figure 7B**). The response to mechanical unloading was rapid: 116 phosphosites changed after 1 h (adj. p < 0.05, |log₂FC| > 0.5) and 264 after 24 h, whereas only 13 sites distinguished 24 h from 1 h, indicating that the bulk of the response was established acutely and then sustained (**Figure 7C**). The acute phosphoproteomic response in cardiac organoids was characterized by a loss of signal; 100/116 (1 h) and 224/264 (24 h) sites were higher in loaded controls. Therefore, unloading in human cardiac organoids is predominantly associated with a loss of protein phosphorylation. Regulated sites included Z-disc and sarcomeric proteins encoded by cardiomyopathy genes (LDB3^S267^, PDLIM5^S76^, MYBPC3^S275^, TPM1^S216^), the dyad organiser JPH2^S534^, and the Hippo-pathway components AJUBA^S137^ and MARK3^S400^.

At the level of inferred kinase activity, 22 kinases were shared with the pediatric after/before-unloading comparison, representing 20.2% of the 109 kinases regulated in either dataset (**Figure 7D–E**). These fell into five categories: GPCR desensitization, TGFβ-superfamily receptor kinases, Ca²⁺ handling and contractility, stress-activated kinases downstream of MAPK, and constitutive kinases (**Figure 7F**). Both datasets predicted *reduced* activity of BMP type I receptor kinases after unloading, which is a druggable node with well-characterised tool compounds.

We next screened several selective inhibitors of type 1 BMP receptor signaling to establish whether inhibiting this axis could improve contractile function pediatric DCM. Small molecules were screened in a patient-derived iPSC line harbouring a pathogenic variant in *TPM1* (c.475G>A) and an isogenic gene-corrected control line (**Figure 7G**). LDN-214117, the most ALK2-selective and kinome-selective compound tested, increased contractile force in TPM1 (c.475G>A) organoids at four of five doses (17-25% increase; **Figure 7H**) without altering beat rate. Dose-response data for the remaining compounds, and for the isogenic control line, are shown in **Supplementary Figure S10**. LDN-214117 also increased force in the control line (1.25-5 µM, ∼30% at 2.5 µM), again without altering beat rate. K02288 increased force at 2.5 µM in TPM1 (c.475G>A) organoids and at 2.5 and 5 µM in the control line, and slowed beating in both, whereas ML347 and LDN-212854 did not increase force; LDN-212854 slowed beating without a force increase, indicating that rate reduction alone does not account for the inotropic effect. Finally, we tested zilurgisertib (INCB000928), an orally bioavailable, selective ALK2 inhibitor. Zilurgisertib reproduced the increase in contractile force in TPM1 (c.475G>A) organoids at the highest dose tested (10% increase at 5 µM, p = 0.007; Figure 7I).

To assess whether the force increase involved structural change, human cardiac organoids treated with DMSO (vehicle control) or ALK2 inhibitors were labelled for α-actinin (ACTN2), TPM1 and Titin (TTN) **(Supplementary Figure S11)**. ALK2 inhibition resulted in more intense ACTN2 levels with sarcomere architecture preserved in all conditions. Further, LDN-214117-treated cardiac organoids displayed more intense TPM1 and TTN labelling. Together, these findings suggest ALK2 inhibition restores sarcomere structure in line with improved contractile kinetics in human cardiac organoids.

## Discussion

This study provides a comprehensive analysis of the phosphoproteomic and proteomic landscape of pediatric DCM with and without mechanical unloading. We report that long-term VAD support induces a substantial molecular shift toward a healthy signaling state. However, although 82.5% of disease-associated phosphosites shifted directionally toward healthy myocardium, only ∼14% of affected phosphosites (and approximately half of dysregulated kinases) reached statistical significance, indicative of partial molecular recovery. Unlike prior multi-omic studies that profiled adult DCM myocardium at the time of LVAD implantation and stratified patients based on clinical outcomes^24^, our study included samples collected both before and after mechanical unloading. This study design enabled direct assessment of unloading-induced phosphoproteomic remodelling in a pediatric setting for the first time. In addition, correlation with clinical parameters, concordance analyses, and recovery score analyses revealed that the core disease phosphosignature remains largely unperturbed after mechanical unloading, despite directional movement toward a healthy state.

A key finding across all analyses was that the phosphoproteome induced by VAD support represents a largely distinct molecular state. Consistent with this observation, mechanical unloading did not reduce the overall phosphoproteomic distance from healthy tissue in the PCA space, despite a directional shift of disease-associated phosphosites toward the healthy state. A similar conclusion was reached at single-nucleus resolution in adult end-stage HF, where recovered hearts exhibited a distinct biological state rather than reverting to normal, while mechanically unloaded hearts without functional recovery displayed an intermediate phenotype^41^. Notably, the strongest recovery-associated signatures were localised to macrophages and fibroblasts, where recovery was accompanied by downregulation of TGF-β signaling. This points to the same superfamily we implicate in our work, though via the TGF-β rather than the BMP arm, and in cell types our bulk data does not distinguish. These changes may reflect disease progression independent of hemodynamic stress, the molecular consequences of the unloaded state itself, such as altered mechanosensing in the absence of wall stress, or both^42,43^. Clinically, this is potentially important because hemodynamic improvement during VAD support may overestimate the extent of true molecular recovery and could explain why some patients who appear to functionally recover subsequently relapse^17^.

Using the recovery score metric approach, we identified signaling pathways that recovered after unloading and those that remained persistently dysregulated relative to healthy myocardium. ERK signaling was downregulated in pediatric DCM heart tissue and further suppressed after mechanical unloading, suggesting that unloading alone is insufficient to restore ERK activity. This finding contrasts with studies in adult DCM and animal models, where ERK signaling has often been reported as activated and linked to maladaptive remodelling^44–47^, and where pharmacological ERK inhibition has improved cardiac function in selected cardiomyopathy models^48,49^. Given that both ERK hyperactivation and hypoactivation have been linked to adverse remodelling in different cardiac contexts^20,50^, the consequences of sustained ERK suppression in the pediatric heart failure setting warrant further investigation. Interestingly, in parallel studies, we identified that restoration of the neuregulin/ERBB signaling axis, which activates MAPK/ERK signaling, rescues cardiac functional deficits in diverse genetic iPSC models of pediatric DCM.

Minimal recovery of phosphosites associated with metabolism together with persistent, or even intensified, AMPK signaling suggest that mechanical unloading does not normalize the metabolic state of the failing myocardium and that cellular energy stress persists despite hemodynamic relief. This may reflect ongoing disease-related metabolic dysfunction^51,52^ and/or the energetic demands of active remodelling. Sustained AMPK activation could also represent a cytoprotective adaptation rather than purely a disease marker^53^. Together, these findings identify AMPK and its downstream metabolic network as candidate targets for strategies aimed at improving metabolic recovery during VAD support^54^.

We also identified phosphosites associated with recovery of the disease phenotype, based on changes in LVEDd and BNP, including a subset favourably affected by mechanical unloading. Correlations with LVEDd were more numerous, whereas BNP-associated sites were more responsive to unloading, consistent with prior observations that BNP changes rapidly and sensitively with cardiac load^55^. Among these phosphosites many have been implicated in DCM-related biology, including TNS1, which has been linked to fibrotic signaling^56^; XIRP2, a modifier of DCM pathogenesis^57^; and CD44, whose inhibition attenuates cardiac inflammation, fibrosis, and heart failure progression^58^. These phosphosites represent candidate molecular markers of reverse remodelling and potential mediators of the beneficial effects of unloading.

To isolate the acute effects of mechanical unloading from the systemic and chronic changes occurring in patients with end-stage disease, we used a human cardiac organoid model developed by our group^28^. The phosphoproteome shifted rapidly in response to mechanical unloading with most changed detected at 1 h post-unloading sustained at 24 h. Comparison to human tissue samples from patients with end-stage disease identified a core group of load-sensitive kinases including type 1 BMP receptors. BMP signaling was elevated in pediatric DCM hearts relative to healthy control tissues, suppressed after mechanical unloading toward healthy levels, with modest overshoot, and was also suppressed acutely within 1 hour following mechanical unloading *in vitro* in human iPSC-derived cardiac organoids. Selective inhibition of the type 1 BMP receptor ALK2 with K02288 and LDN-214117 increased contractile force in a patient-derived iPSC line, suggesting that pharmacological inhibition of this pathway recapitulates some of the beneficial effects of mechanical unloading and could be beneficial in children with DCM. These findings are consistent with previous work implicating increased BMP activity in pathological remodeling following cardiac stress. BMP2 and BMP4 promote cardiac hypertrophy and are increased in models of pressure overload and angiotensin II-induced cardiac disease, and circulating BMP4 is elevated in patients with HF^59^. ALK2 was shown to be an important mediator of this response, because its cardiomyocyte-specific deletion or pharmacological inhibition reduces cardiac hypertrophy and fibrosis^60^.

It is important to note that the incomplete restoration of the phosphoproteome does not argue against device weaning in appropriately selected patients. However, our findings suggest that the molecular state achieved after unloading may be vulnerable to relapse if pathological signaling is persistent. By distinguishing phosphorylation changes that recover, persist, or emerge after mechanical unloading, our study defines how key molecular networks and signaling cascades are modulated by mechanical unloading. It follows that these pathways, kinases, and phosphosites could provide potential targets for adjunctive strategies aimed at stabilising myocardial recovery after VAD support.

## Conclusion

This study shows that long-term VAD unloading in pediatric end-stage DCM drives partial normalization of the myocardial phosphoproteome but does not fully restore a healthy molecular state. Persistent abnormalities, including sustained AMPK activation, ERK/MAPK suppression, limited metabolic recovery, and residual dysregulation of key phosphosites indicate ongoing disease biology and/or unloading-specific remodelling, which may underlie the risk of relapse after VAD explantation. A subset of this response can be replicated in human cardiac organoids, and pharmacological inhibition of one of the shared nodes, BMP type I receptor signaling, increased contractile force in a genetic DCM model. These findings support caution in VAD weaning decisions and highlight candidate biomarkers and therapeutic targets for monitoring molecular recovery during mechanical support.

## Limitations

The study is limited by its focus on end-stage pediatric DCM with one of the longest VAD support durations compared to other series^12,61,62^. Echocardiographic assessment was performed under full device support without formal weaning trials. The small number of successfully weaned patients, lack of explant samples, and heterogeneity in device type further limit precise definition of recovery-specific and device-specific effects.

## Acknowledgements

We are deeply grateful to the patients, organ donors, and their families whose tissue contributions made this study possible. We thank the Royal Children’s Hospital Cardiology, Cardiac Surgery, Intensive Care, and Transplant teams for their care of children requiring mechanical circulatory support. We also thank the Melbourne Children’s Heart Tissue Bank for access to clinical samples and support with tissue collection and processing. We acknowledge Compounds Australia (www.compoundsaustralia.com) for their provision of specialised compound management and logistics research services to the project. We thank the Murdoch Children’s Research Institute iPSC Derivation and Gene Editing Facility for the generation of the *TPM1* hiPSC line used in this study. The Murdoch Children’s Research Institute is supported by the Victorian Government’s Operational Infrastructure Support Program. We acknowledge members of the MCRI Functional Phosphoproteomics laboratory for their technical support and assistance with phosphoproteomic and proteomic data generation.

## Author contributions

V.I., I.E.K., S.J.H., K.I.W., E.R.P. and D.A.E. conceived the project and designed studies. V.I., M.S.-M., A.T.L.Z., H.A.H., H.L.P., A.T.P., I.K., T.C., K.K., R.J.M., K.I.W. contributed to the acquisition and/or analysis of data. V.I., H.A.H., A.T.L.Z., R.J.M., S.J.H., K.I.W., D.A.E., E.R.P. contributed to the interpretation of data. E.B., S.P., R.G.W., J.M., C.P.B., R.J.M., J.I., I.E.K., S.J.H., K.I.W., D.A.E., E.R.P. contributed analysis tools, resources and/or supervision. D.A.E. and E.R.P. acquired funding. V.I., K.I.W., D.A.E., E.R.P. wrote the original draft, all authors contributed to revisions and approved the final version of the paper.

## Disclosures

R.J.M., and E.R.P. are cofounders and scientific advisors of and hold equity in Dynomics Inc and E.R.P. is a co-founder, advisor and holds equity in Ibnova Therapeutics, biotechnology companies focussed on the development of heart failure therapeutics. C.P.B. discloses a financial relationship with Admedus. All other authors report no conflicts of interest.

**Supplementary table S1.** Curated pathway gene sets used for recovery-score analysis. Provided as a separate Excel file.

**Supplementary table S2.** Recovery scores for every phosphosite included in the pathway analysis. Provided as a separate Excel file.

## Abbreviations

AMPK: AMP-activated protein kinase
BNP: brain natriuretic peptide
BSA: body surface area
DCM: dilated cardiomyopathy
ECMO: extracorporeal membrane oxygenation
EF: ejection fraction
ERK: extracellular-regulated kinase
GO: gene ontology
GRK: G-protein-coupled receptor kinase
HF: heart failure
LV: left ventricle / left ventricular
LVAD: left ventricular assist device
LVEDd: left ventricular end-diastolic diameter
MAPK: mitogen activated protein kinase
MS: mass spectrometry
ORA: over-representation analysis
PCA: Principal Component Analysis
RS: recovery score
VAD: ventricular assist device.

