## Supplementary Figures S1-S11 for "Mechanical Unloading Partially Restores Myocardial Signaling in Pediatric Dilated Cardiomyopathy"

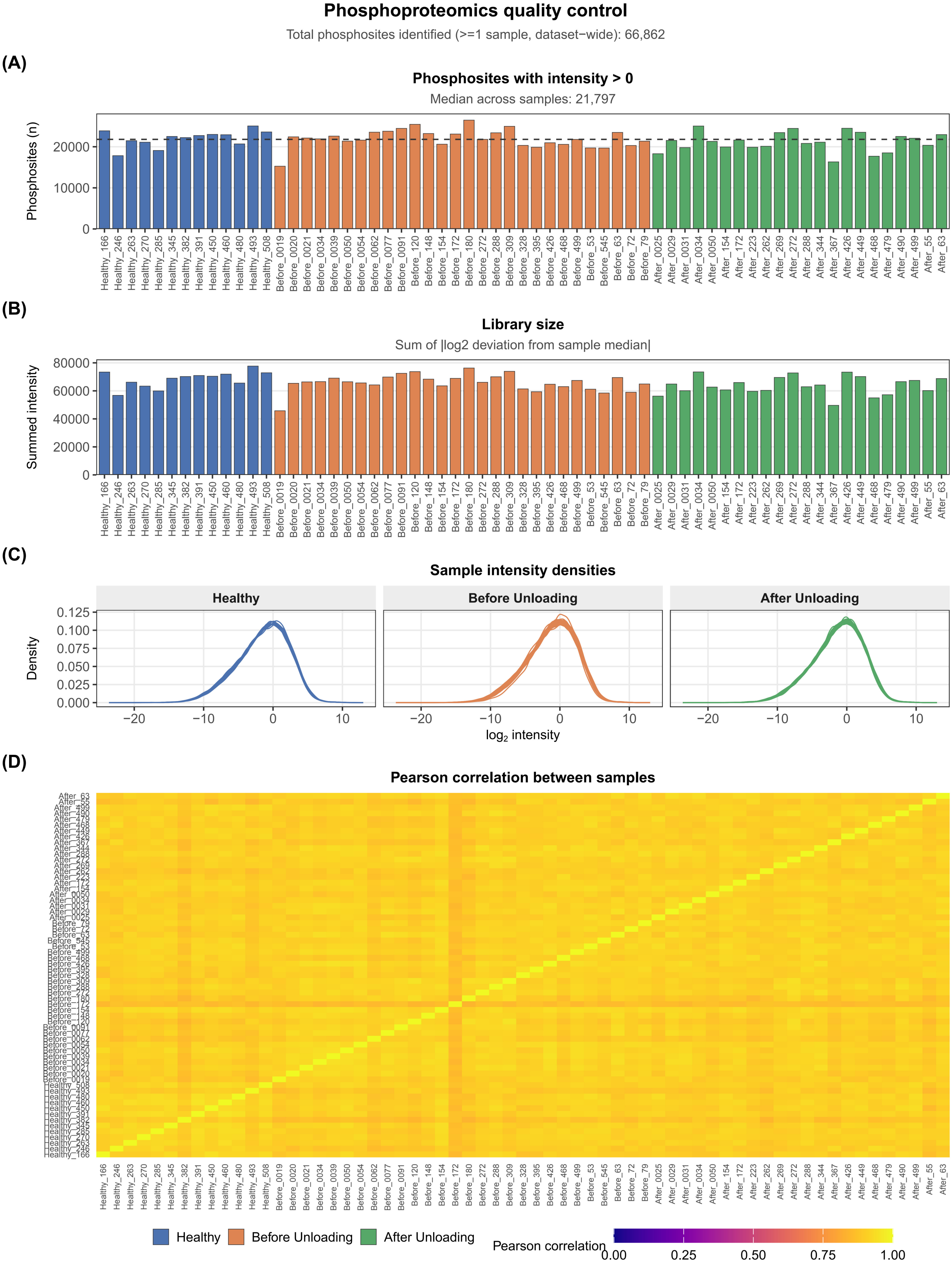


**Supplementary Figure S1.** Quality control metrics for healthy donor myocardium (blue) and pediatric DCM myocardium before (orange) and after (green) VAD-mediated mechanical unloading. (A) Number of detected phosphosites per sample, with a median of 22,618 (dashed line) and 69,654 phosphosites identified across the dataset. (B) Total phosphosite signal intensity per sample. (C) Distribution of log2-transformed phosphosite intensities across samples, stratified by group. (D) Heatmap of pairwise Pearson correlation coefficients between samples, demonstrating overall similarity of phosphoproteomic profiles.

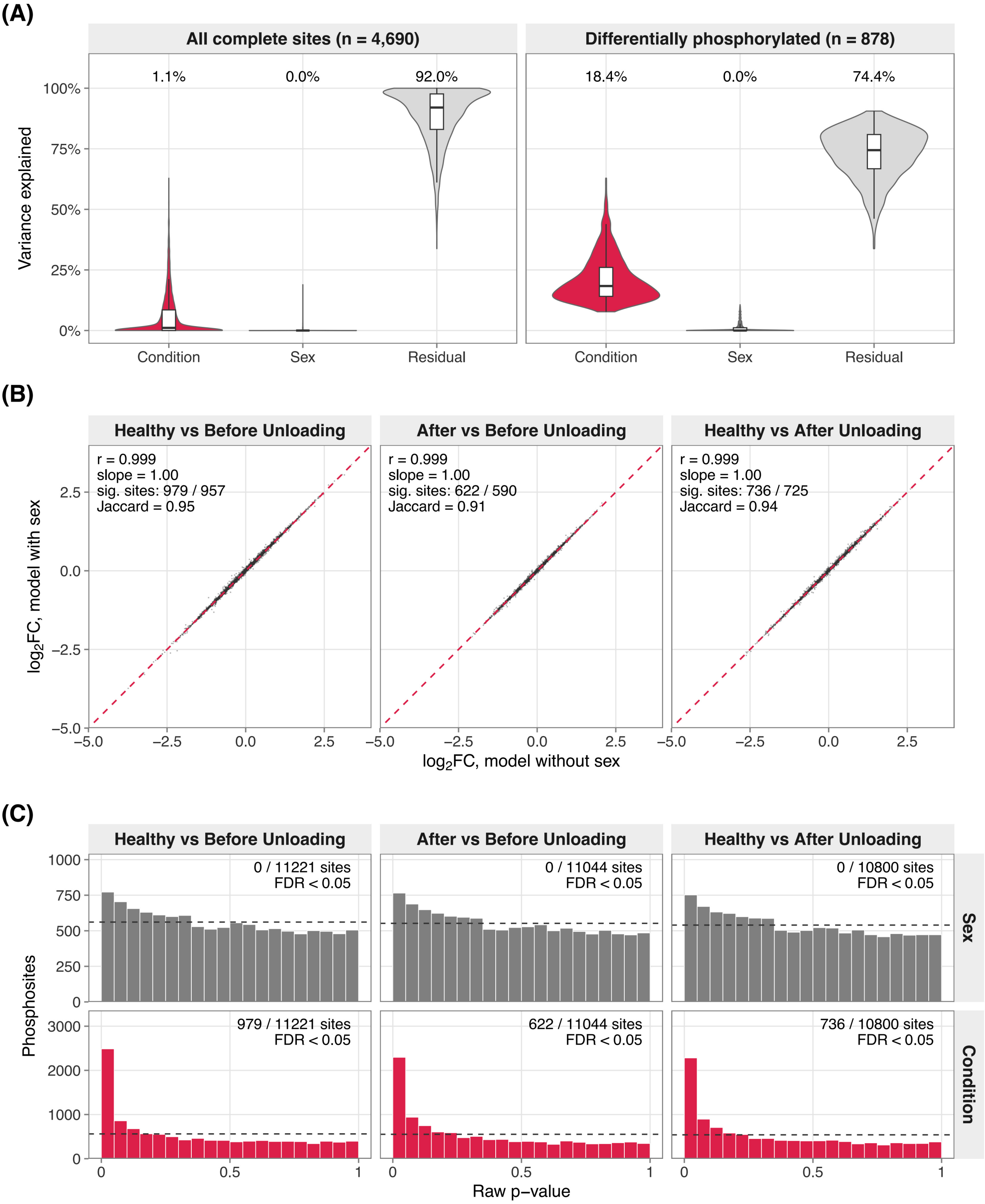


**Supplementary Figure S2.** (A) Variance explained by condition, sex and residual variation (variancePartition, adjusted for age) for phosphosites quantified in all samples (left, n = 4,690) and those differentially phosphorylated (FDR < 0.05) in at least one comparison (right, n = 878); numbers are medians. (B) Log2 fold changes from limma models with and without sex as a covariate (both age-adjusted), each comparison on its own filtered site set. Dashed line, identity; labels give Pearson r, slope, significant sites (FDR < 0.05) with/without sex, and the Jaccard index of the two significant-site sets. (C) Raw p-value distributions for the sex term (top) and condition (bottom) from the same model. Dashed line, count expected under no effect; labels give significant sites (FDR < 0.05) out of all tested.

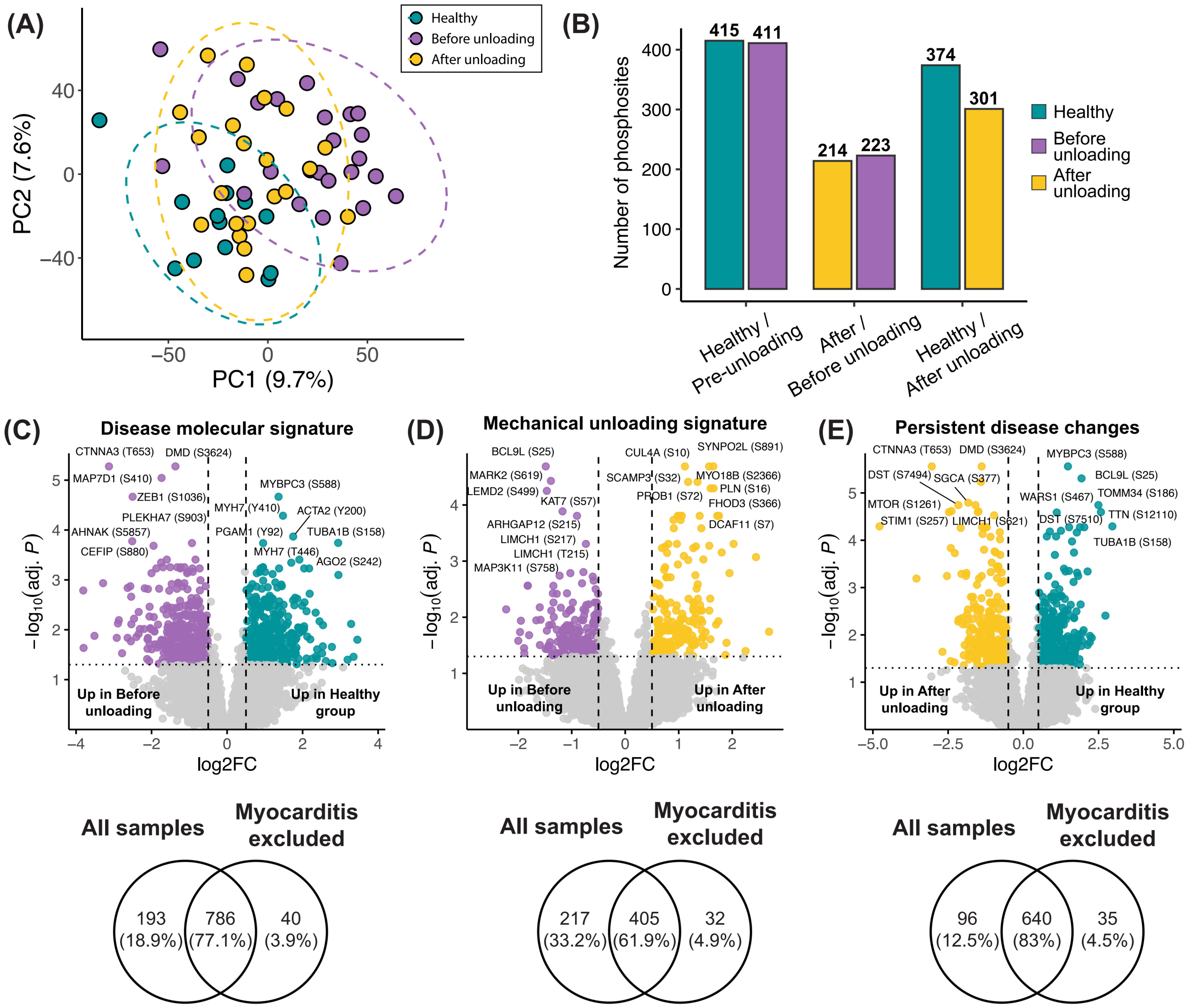


**Supplementary Figure S3.** Sensitivity analysis results after exclusion of 5 myocarditis patients, demonstrating consistency with the full cohort analysis. (A) Principal component analysis plot showing dimensional distribution of the samples across Healthy, Before unloading, and After unloading groups in the reduced cohort. (B) Bar plot showing the number of significantly differentially phosphorylated sites across pairwise comparisons (Healthy / Before unloading, After / Before unloading, Healthy / After unloading) in the myocarditis-excluded dataset. (C–E) Volcano plots for each pairwise comparison with selected phosphosites labelled, accompanied by Venn diagrams showing high overlap (62%–83%) between significantly dysregulated phosphosites in the full and myocarditis-excluded experiments.

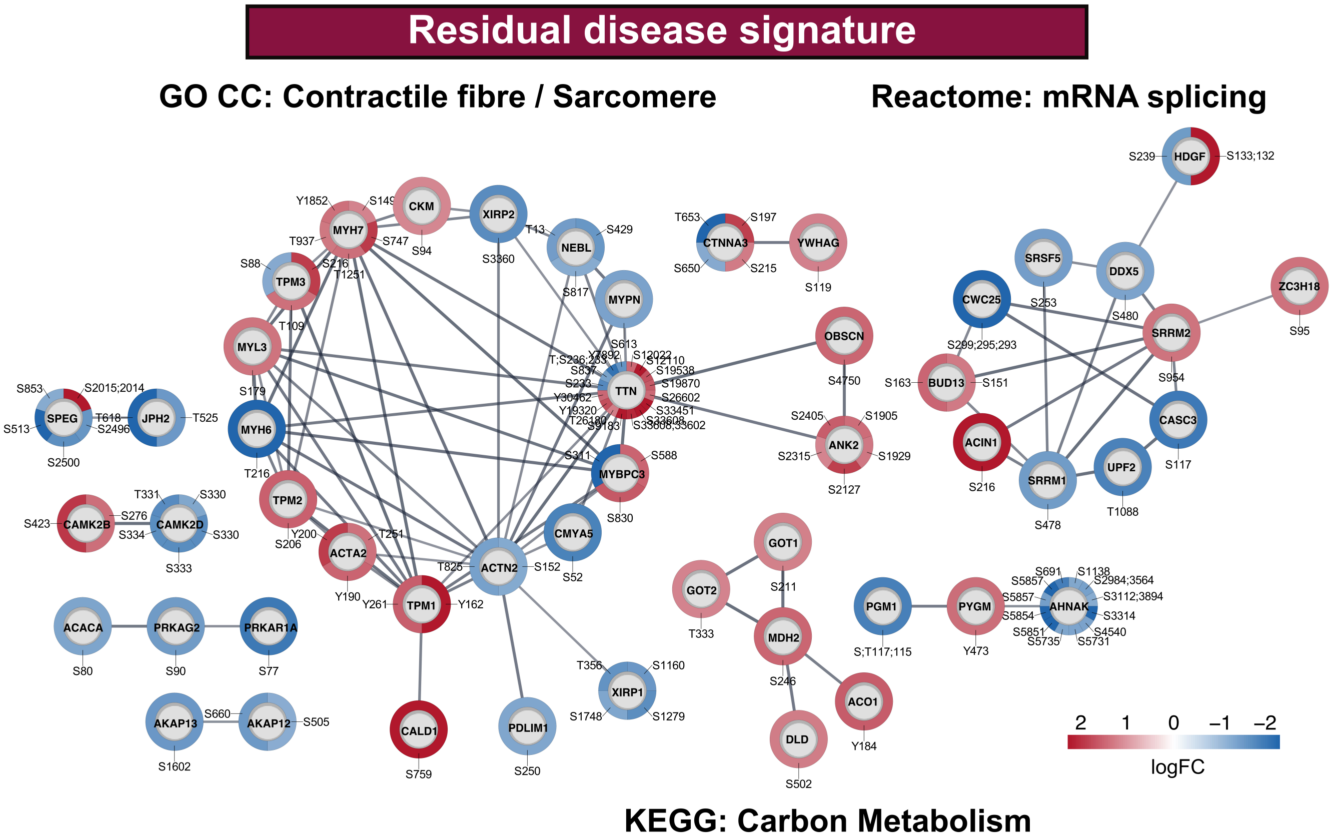


**Supplementary Figure S4.** Protein-protein interaction network of phosphosites uniquely dysregulated in Healthy / Before unloading and not recovered after mechanical unloading, representing the residual disease signature, enriched for GO CC: Contractile Fibre/Sarcomere, Reactome: mRNA Splicing, and KEGG: Carbon Metabolism with STRINGdb.

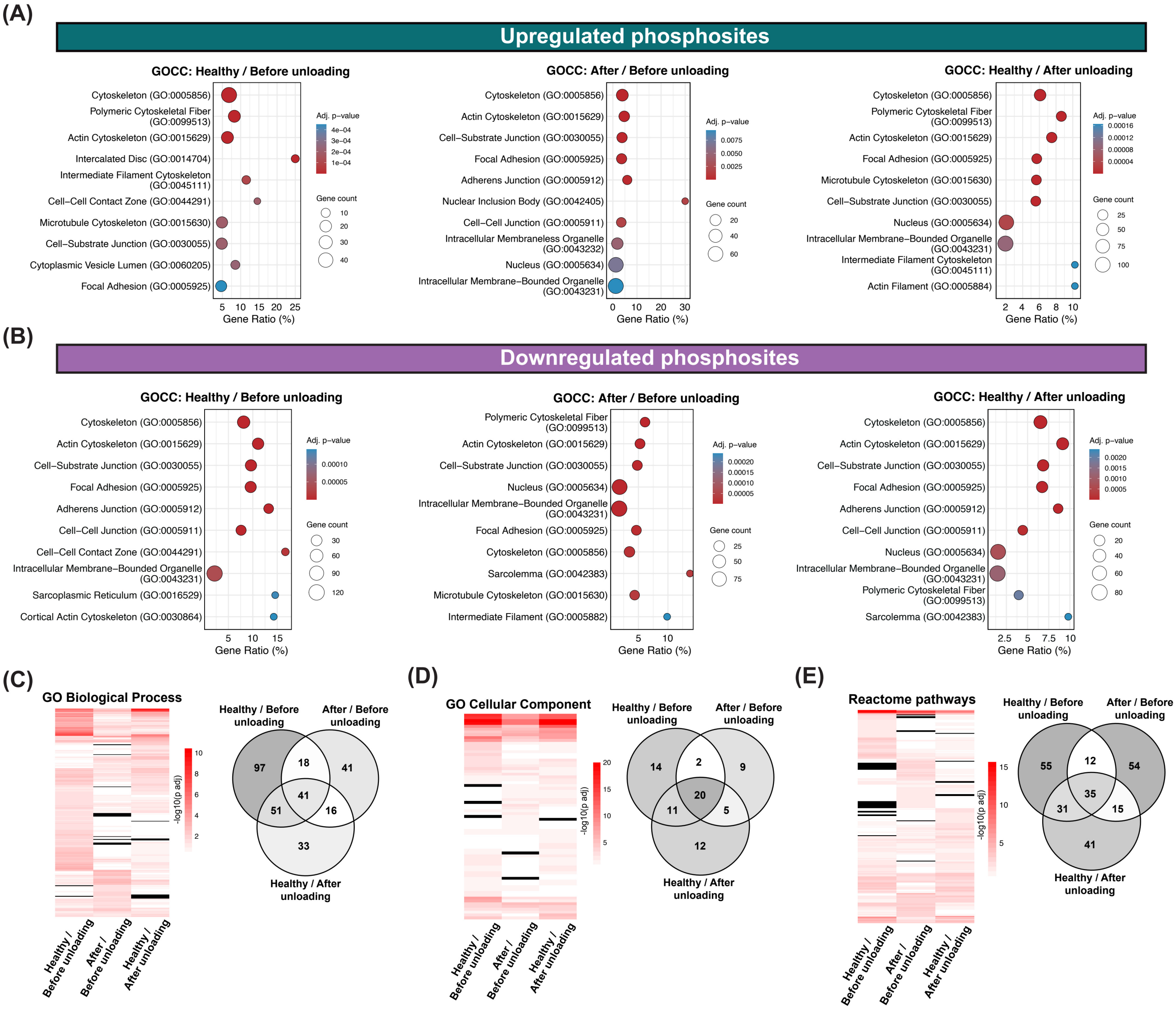


**Supplementary Figure S5.** (A) Over-representation analysis dot plots for GO Cellular Component terms enriched in upregulated phosphosites across all three comparisons (Healthy / Before unloading, After / Before unloading, Healthy / After unloading); dot size reflects gene count, colour reflects adjusted p-value. (B) Over-representation analysis dot plots for GO Cellular Component terms enriched in downregulated phosphosites across all three comparisons. (C-E) Heatmaps of enrichment significance (–log10 adjusted p-value) and corresponding Venn diagrams showing the overlap of enriched terms between all three comparisons, separately for GO Biological Process (C), GO Cellular Component (D), and Reactome ontologies (E).

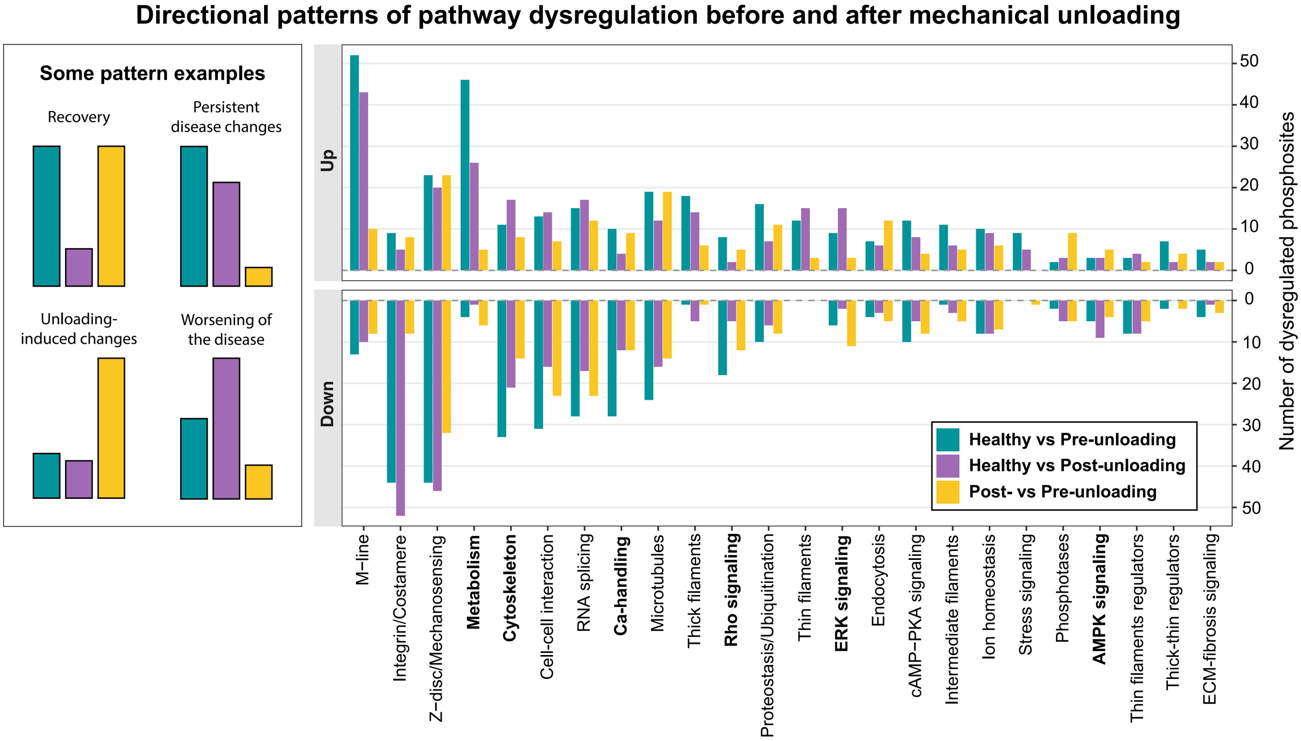


**Supplementary Figure S6.** Diverging bar plot showing the number of significantly dysregulated phosphosites per manually curated functional module across all three comparisons, with bars extending upwards for upregulated and downward for downregulated phosphorylation sites. Selected pattern examples for suggested interpretation showed on the left side of the plot.

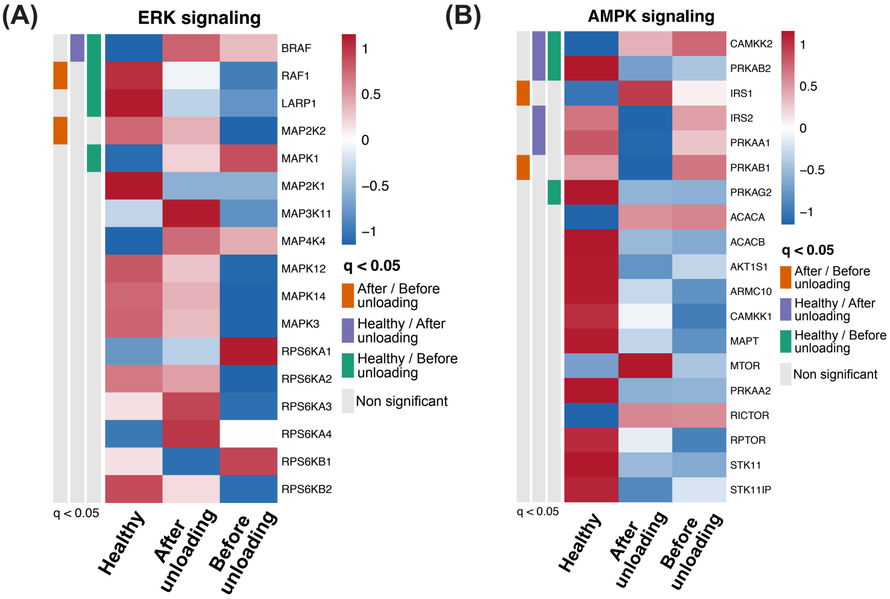


**Supplementary Figure S7.** Heatmaps showing z-scored protein abundance across Healthy, Before unloading, and After unloading groups for proteins involved in ERK signaling (A) and AMPK signaling (B). Colour bars on the left indicate statistical significance ($q < 0.05$) for each pairwise comparison (Healthy / Before unloading, After / Before unloading, Healthy / After unloading).

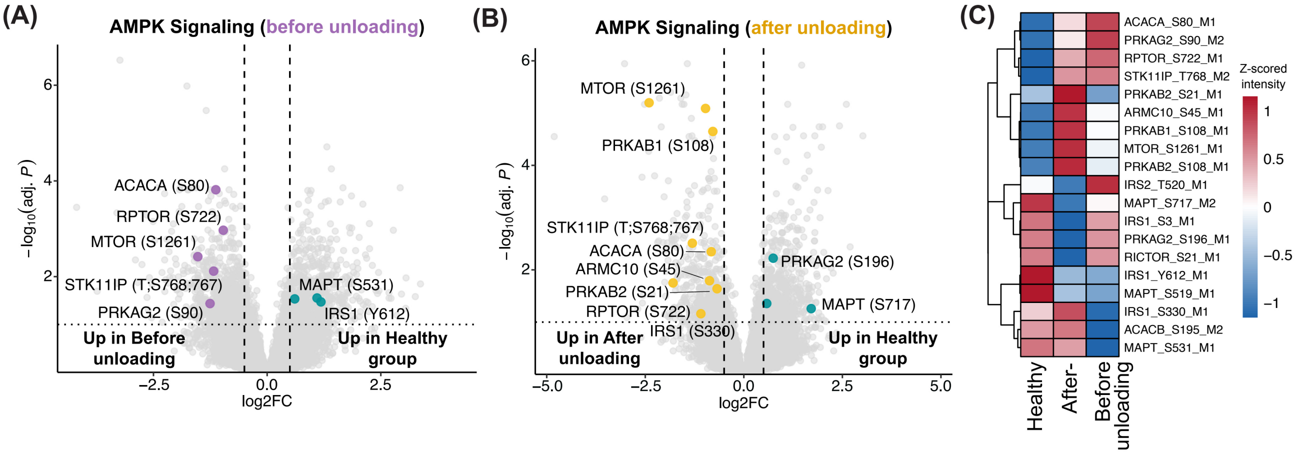


**Supplementary Figure S8.** (A, B) Paired volcano plots of AMPK signaling phosphosites before (Healthy / Before unloading, A) and after (Healthy / After unloading) mechanical unloading, with selected phosphosites labelled. (C) Heatmap of z-scored intensities for AMPK signaling phosphosites across Healthy, Before unloading, and After unloading groups.

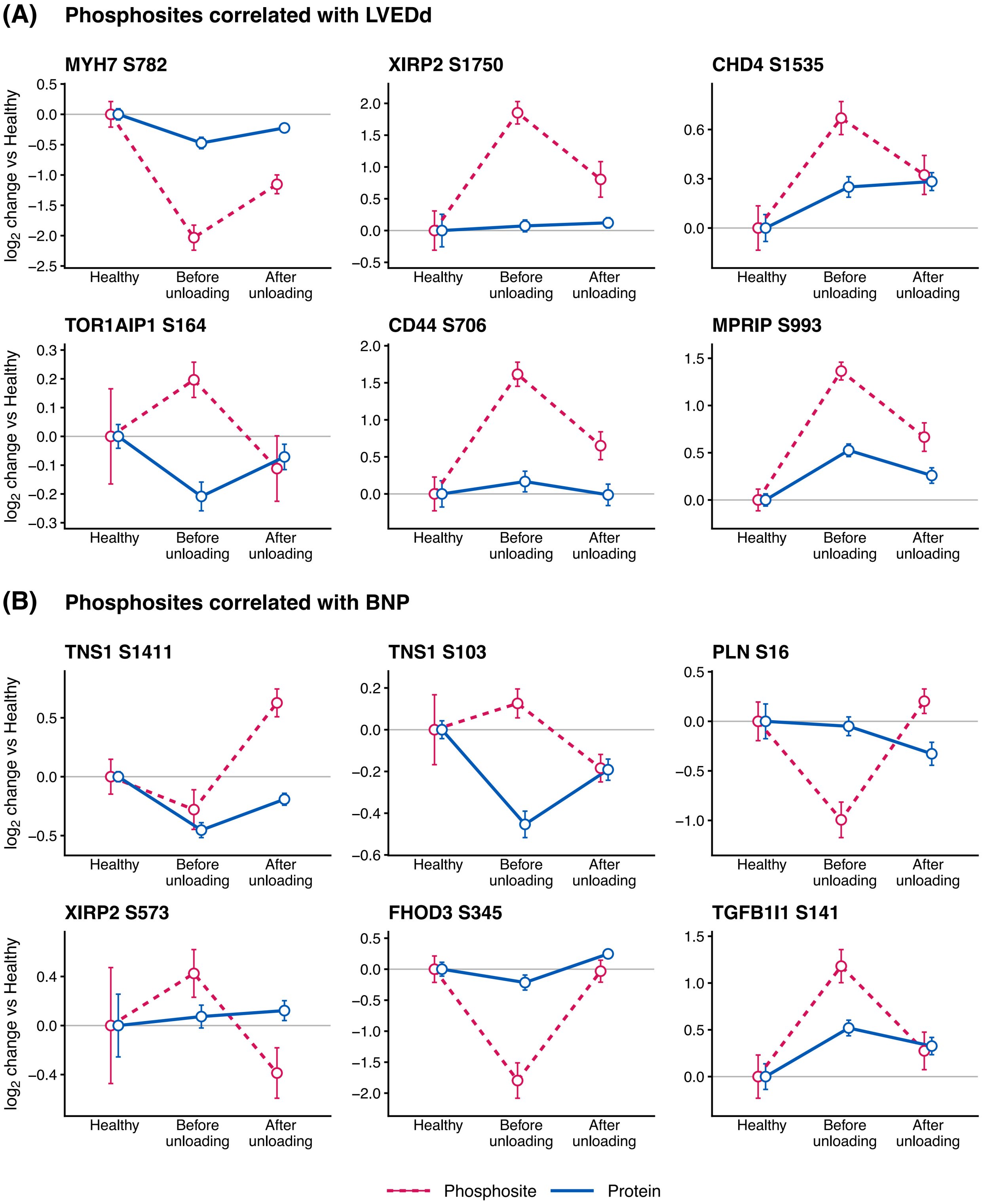


**Supplementary Figure S9.** Group means of selected phosphosites (magenta, dashed) and their corresponding total protein abundances (blue, solid) in Healthy, Before unloading and After unloading groups, shown as log2 change relative to the Healthy mean; error bars, SEM. (A) Phosphosites significantly correlated with LVEDd. (B) Phosphosites significantly correlated with BNP. All shown sites responded to mechanical unloading, and in most, the change in phosphorylation differs from the change in protein abundance, indicating regulation at the level of phosphorylation rather than protein expression.

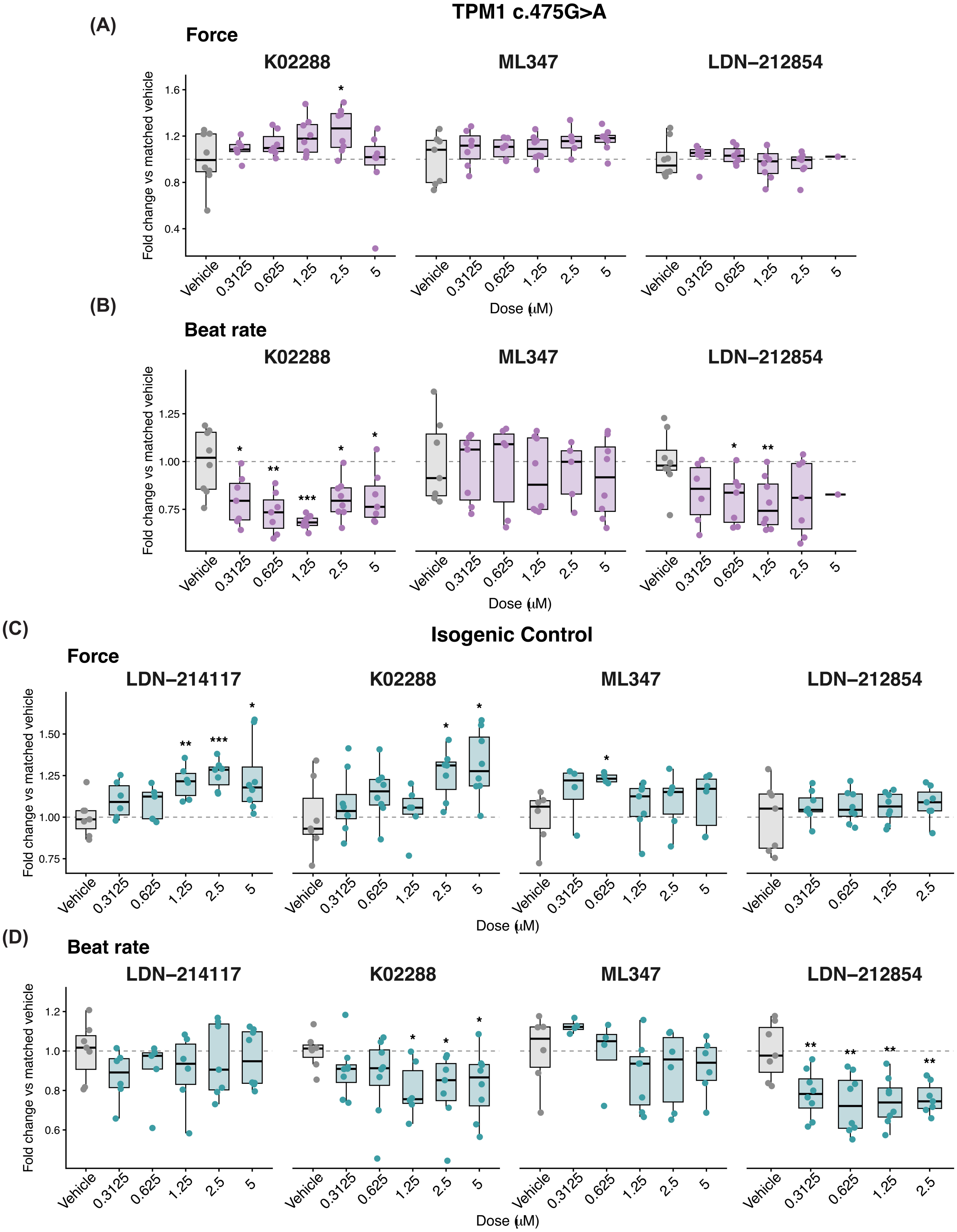


**Supplementary Figure S10.** Contractile force (A, C) and beat rate (B, D) in TPM1 (c.475G>A) (A, B) and isogenic control (C, D) cardiac organoids after 48h treatment with BMP type I receptor inhibitors at 0.3125–5 µM. Values are fold change relative to matched vehicle on the same plate. Boxes show median and interquartile range; points are individual organoids. Welch t-test versus matched vehicle, uncorrected for multiple comparisons: *$p < 0.05$, **$p < 0.01$, ***$p < 0.001$.

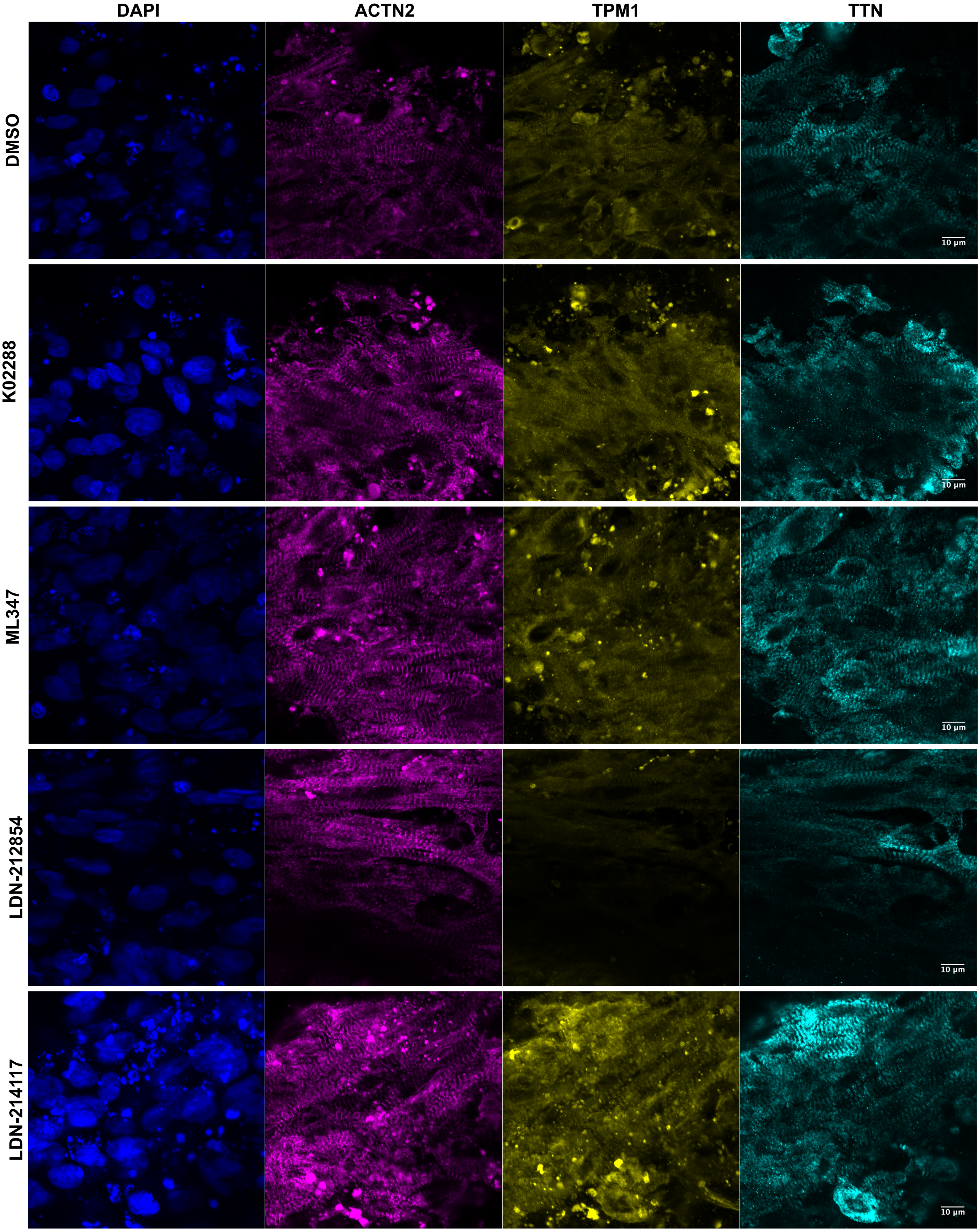


**Supplementary Figure S11.** Representative immunofluorescence of TPM1 (c.475G>A) cardiac organoids treated for 48 h with vehicle (DMSO) or BMP type I receptor inhibitors K02288, ML347, LDN-212854 and LDN-214117 (each at 2.5 µM), stained for α-actinin (ACTN2), TPM1 and titin (TTN), with DAPI counterstain. One representative field per condition. All images were acquired using identical settings. Intensity is shown for illustration; quantitative comparison was not performed. Scale bar, 10 µm.
